# CAR-CellGemma: single-pass continuous perturbation decoding unifies CAR-T engineering and clinical stratification

**DOI:** 10.64898/2026.12.09.772501

**Authors:** Rongsong Ling, Caihua Zhang, Guanghua Zhou, Gan Xiong, Kang Li, Demeng Chen, Maosheng Cheng, Ruoxing Zhou

**Affiliations:** Department of Hematology, Center for Translational Medicine, The First Affiliated Hospital, Sun Yat-sen University, Guangzhou, 510080, China; Hospital of Stomatology, Guangdong Provincial Key Laboratory of Stomatology, Guanghua School of Stomatology, Sun Yat-sen University, Guangzhou, 510055, China; Department of Laboratory Medicine, The First Affiliated Hospital, Sun Yat-sen University, Guangzhou, 510080, China

**Keywords:** CAR-T cell therapy, perturbation prediction, single-cell language model, *in silico* genetic screening, clinical outcome stratification

## Abstract

Chimeric antigen receptor T-cell (CAR-T) discovery remains siloed from trials; deep perturbation models rarely beat linear baselines on unseen edits, while autoregressive cell language models suffer slow, truncated decoding. Harmonizing 102 human single-cell cohorts (10,357,342 cells; 28,676 transitions), CAR-CellGemma pairs cache-preserving shared key–value low-rank adaptation of CellGemma-E4B with bounded feature-wise linear modulation for single-pass continuous 20,273-gene residual decoding (≈0.71 s; 21.75 GiB). Across 21 arms on four zero-leakage axes, CAR-CellGemma led every axis, lifting macro correlation 3.9-fold at ≈19-fold lower latency over base CellGemma and outperforming Coexpr-SVD (wins in 81.2% of unseen-edit comparisons, *P* = 2.8 × 10^−10^) and Ridge across 11 blind hospitals. Zero-shot *in silico* screening of 36 edits and CAR designs exposed a quiescence artifact in essential T-cell receptor knockouts, defining a bioenergetic, low-interferon filter replicated *in silico* across 11/12 and 12/12 external products. Without perturbation-stage outcome supervision, frozen representations led 19 models across 632 patients (AUROC 0.688; AUPRC 0.793), improved exploratory Day-35 landmark survival (pooled *n* = 69, *P* = 0.032; blind C 0.812, 95% CI 0.590–0.964, *n* = 21, 9 events), and matched remodeling across 107 unseen patients (461,690 T cells; Day-28 *P* = 0.0002).

**Key Points:**

- Cache-preserving shared key–value LoRA and bounded FiLM decode 20,273 continuous gene residuals in one pass (≈0.71 s) on one GPU.
- Using 102 harmonized human cohorts, CAR-CellGemma outperforms linear baselines across unseen edits, unseen patients, and 11 blind hospitals.
- Essential T-cell receptor knockout controls expose a quiescence artifact, establishing a reproducible bioenergetic–interferon filter across 12 external products.
- Outcome-unsupervised perturbation representations match the pretreatment clinical ceiling, improve exploratory Day-35 survival, and recapitulate remodeling in 107 unseen patients.

## Introduction

Chimeric antigen receptor T-cell (CAR-T) therapies targeting CD19, BCMA, GPC3, GD2, or IL-13Rα2 induce durable remissions across hematologic malignancies, solid tumors, and autoimmune diseases [1–7], yet relapse remains frequent. Longitudinal single-cell RNA sequencing (scRNA-seq) links failure to CAR-T exhaustion and natural killer (NK)-like dysfunction [8, 9], myeloid–stromal immunosuppression [10, 11], and antigen escape [12, 13]. Despite converging T-cell programs, CAR-T computation remains fragmented across four areas: descriptive atlases such as ImmunoCAR Atlas lack perturbation simulation [14]; outcome-supervised predictors (ScRAT, PERCEPTION, CellPhenoX, COMPASS, and pan-hematologic panels) stratify static baselines rather than post-infusion kinetics [15–19]; CRISPR and CAR signaling screens identify enhancers (*SUV39H1*, *PTPN2*, *FOXO1*, *ID3*, CD40 motifs) in preclinical assays lacking clinical transfer [20–27]; and zero-shot CellGemma or LeukoFlux studies focus on tumor-side antigen priming rather than intrinsic T-cell engineering or patient trajectories [28, 29].

Single-cell foundation models (Geneformer [30], scGPT [31], scFoundation [32], Universal Cell Embeddings [33]) and perturbation networks (GEARS [34], CPA [35]) face three barriers exposed by 2025–2026 benchmarks. First, deep models rarely outperform linear baselines (Coexpr-SVD, Ridge) on unseen edits [36], while standard correlations inflate systematic shifts rather than perturbation residuals [37]. Second, an immune-aware benchmark by Lee and Ryu showed that primary-immune unseen-gene generalization trails simple baselines and decouples pathway concordance from shift amplitude [38], matching causal-transport evidence favoring contextual diversity over scale alone [39]. Third, text-native cell language models (C2S-Scale [40], CellGemma [28]) enable open-vocabulary conditioning, yet discrete autoregressive decoding obscures low-abundance genes beyond Top-1,000 prompts, assigns zero to approximately 19,000 transcripts that are not generated, and incurs multi-minute latency [41, 42].

Here, we harmonize 102 non-overlapping human whole-transcriptome scRNA-seq cohorts (10.36 million cells; 28,676 transitions) under four-axis zero-leakage splits and re-architect CellGemma-E4B into CAR-CellGemma, pairing cache-preserving shared key–value (KV) low-rank adaptation (LoRA) [43] with bounded feature-wise linear modulation (FiLM) [44] for single-pass continuous residual decoding on one GPU. Across 21 arms, CAR-CellGemma outperforms linear and foundation baselines across unseen edits and 11 blind hospitals, exposes a T-cell receptor (TCR) quiescence artifact during zero-shot *in silico* engineering, matches the pretreatment clinical ceiling across 632 patients without perturbation-stage outcome supervision, improves exploratory Day-35 landmark survival, and recapitulates patient-paired remodeling across 107 unseen patients.

## Materials and methods

### Pan-CAR atlas harmonization and four-axis zero-leakage splits

We compiled 102 non-overlapping public human whole-transcriptome scRNA-seq cohorts (Supplementary Table S1; Supplementary Methods S1): 52 clinical CAR-T, GD2 CAR-NKT, and myeloma bispecific T-cell engager (TCE) trials [1–13, 45–63], plus 50 preclinical CRISPR knockout (KO), CRISPRi, CRISPRa, knock-in, CAR signaling-domain, drug-sensitization, and chronic-stimulation studies [20–27, 64–66]. Targeted panels, duplicate atlases, murine screens, and CellGemma’s 13 pretraining corpora were excluded [28]. Profiles mapped to CellGemma’s 20,273-gene HGNC vocabulary with measured-gene masks *m*_c_ ∈ {0, 1}^20,273^ (median coverage 96.4%), library-normalized to 10^4^ counts, natural-log transformed (log(1 + *x*)), and quality-controlled to 10,357,342 cells (894 patients/donors) across nine annotated lineages and 28,676 paired transitions.

Ten automated assertions enforced entity, donor, patient, and hospital disjointness across training (18,911), validation (2,052; stratified *n* = 1,500), Axis 1 unseen perturbations (4,012; 31 cohorts), Axis 2 unseen internal patients (449; 10 cohorts), and Axis 3 blind external hospitals (3,252; 11 unseen centers; Table 1). Axis 4 comprised 632 baseline patients (662 pre-infusion blood, marrow, or infusion-product samples across 42 cohorts; 0% post-infusion cells), anchored by 26 primary endpoint cohorts (529 patients; Supplementary Table S2): binary response (22 cohorts, *n* = 439; 12 blind, *n* = 262), complete response (16 cohorts, *n* = 292; 8 blind, *n* = 126), progression-free/event-free survival (PFS/EFS; 14 cohorts, *n* = 242; 6 blind, *n* = 99; blind glioblastoma [GBM], *n* = 26), and 249 landmark pairs. Perturbation training never accessed clinical outcomes.

**Table 1.**
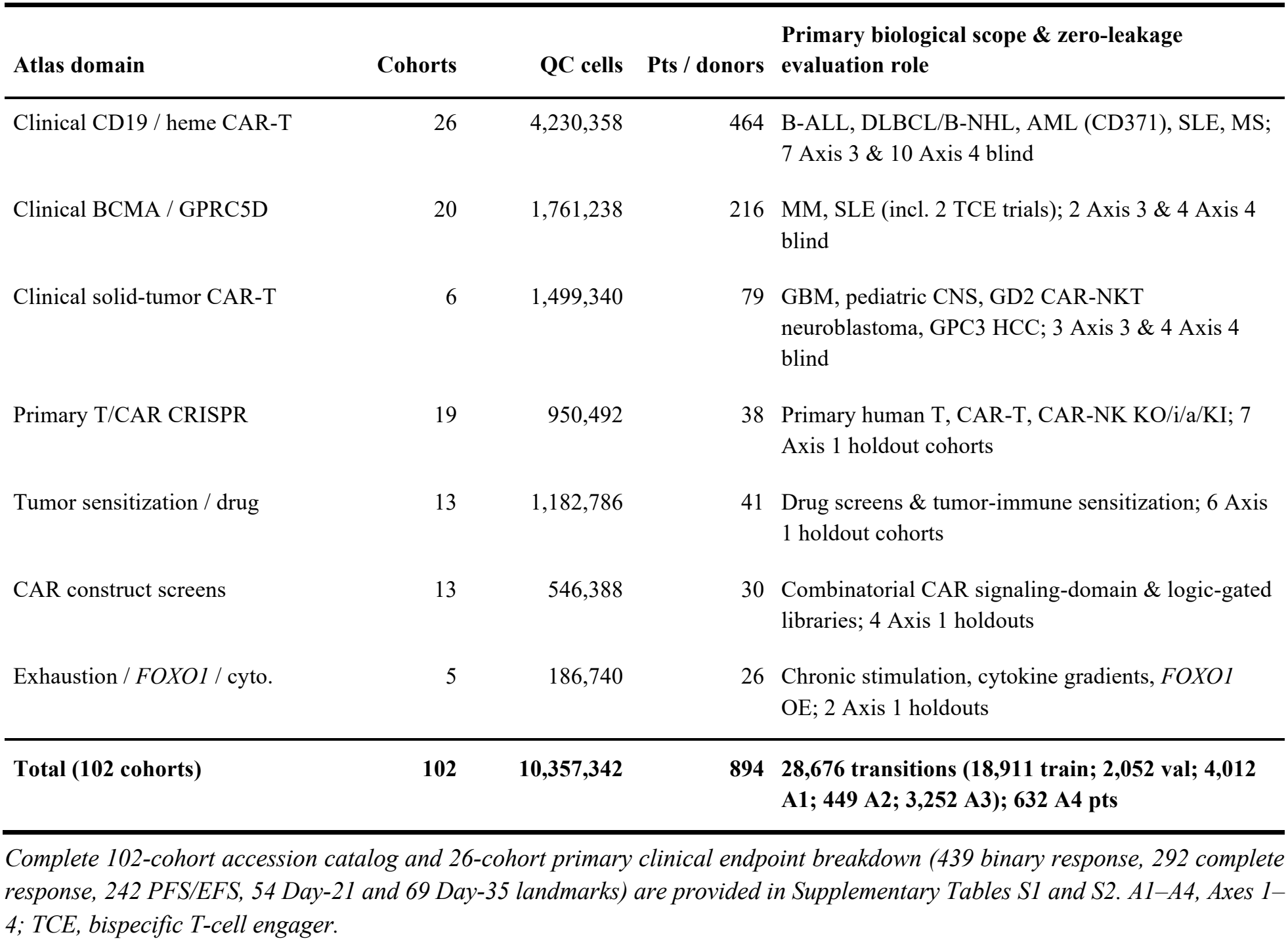
Harmonized 102-cohort human pan-CAR atlas and four-axis zero-leakage evaluation architecture.

| **Atlas domain** | **Cohorts** | **QC cells** | **Pts / donors** | **Primary biological scope & zero-leakage evaluation role** |
|---|---|---|---|---|
| Clinical CD19 / heme CAR-T | 26 | 4,230,358 | 464 | B-ALL, DLBCL/B-NHL, AML (CD371), SLE, MS; 7 Axis 3 & 10 Axis 4 blind |
| Clinical BCMA / GPRC5D | 20 | 1,761,238 | 216 | MM, SLE (incl. 2 TCE trials); 2 Axis 3 & 4 Axis 4 blind |
| Clinical solid-tumor CAR-T | 6 | 1,499,340 | 79 | GBM, pediatric CNS, GD2 CAR-NKT neuroblastoma, GPC3 HCC; 3 Axis 3 & 4 Axis 4 blind |
| Primary T/CAR CRISPR | 19 | 950,492 | 38 | Primary human T, CAR-T, CAR-NK KO/i/a/KI; 7 Axis 1 holdout cohorts |
| Tumor sensitization / drug | 13 | 1,182,786 | 41 | Drug screens & tumor-immune sensitization; 6 Axis 1 holdout cohorts |
| CAR construct screens | 13 | 546,388 | 30 | Combinatorial CAR signaling-domain & logic-gated libraries; 4 Axis 1 holdouts |
| Exhaustion / *FOXO1* / cyto. | 5 | 186,740 | 26 | Chronic stimulation, cytokine gradients, *FOXO1* OE; 2 Axis 1 holdouts |
| **Total (102 cohorts)** | **102** | **10,357,342** | **894** | **28,676 transitions (18,911 train; 2,052 val; 4,012 A1; 449 A2; 3,252 A3); 632 A4 pts** |

*Complete 102-cohort accession catalog and 26-cohort primary clinical endpoint breakdown (439 binary response, 292 complete response, 242 PFS/EFS, 54 Day-21 and 69 Day-35 landmarks) are provided in Supplementary Tables S1 and S2. A1–A4, Axes 1–4; TCE, bispecific T-cell engager.*

### Shared-KV LoRA and bounded FiLM continuous residual operator

Given baseline natural-log expression *x*_ctrl_ and training-fold domain mean-shift prior *x*_base_ = max(0, *x*_ctrl_ + *μ*_domain_), CAR-CellGemma predicts the continuous residual *r* = *x*_pert_ − *x*_base_ across all 20,273 genes in one pass, yielding *x̂*_pert_ = *x*_base_ + *r̂* and Δ_expr_ = *x̂*_pert_ − *x*_ctrl_. Structured prompts encoding perturbation identity, CellGemma knowledge-graph statements, CAR metadata, and top-1,000 baseline/prior gene sentences (capped at 2,560 tokens) are encoded by 42-layer CellGemma-E4B [28]. Rank-16 LoRA adapters [43] attach exclusively to 258 KV-sharing-safe query, output, and MLP projections (0.446% trainable parameters) with 40/42-layer gradient checkpointing, preserving hidden-state parity (cosine = 0.999999) within 21.75 GiB VRAM on one 48 GiB RTX A6000 GPU. Pooled prompt embeddings *h*_ctx_ ∈ R^512^ modulate continuous baseline embeddings *h*_expr_ ∈ R^512^ via bounded FiLM [44], fused through a two-layer SiLU residual MLP into an embedding *h*_fused_ ∈ R^512^ to decode all 20,273 residuals:

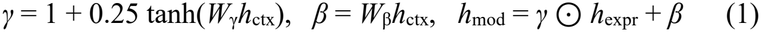

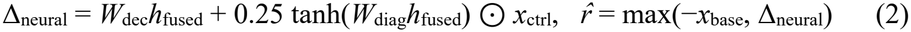

Training ran 1,000 steps (50 warmup, 950 joint; five-bucket polarity-balanced batches) minimizing a six-term biological loss over artifact-masked genes *M*_b_, top-512 and top-50 differentially expressed genes (DEGs; *T*_512_, *T*_50_), and six CAR-T hallmark modules (Supplementary Methods S2):

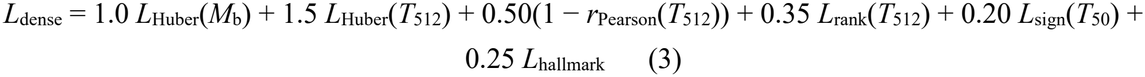

### Benchmarks, *in silico* screen, and clinical/longitudinal validation

All 21 three-axis arms (plus a 49-cohort scaling ablation) were evaluated on identical held-out panels (*n* = 96/axis; 288 total; Supplementary Methods S3), spanning linear/tabular baselines (Coexpr-SVD [36], 512-HVG Ridge, HistGBDT, kNN, Mean Shift, No-Change), foundation/neural models (Geneformer-V2 [30], scGPT [31] linear/FiLM, GEARS [34], CPA [35], scGen [68]), discrete CellGemma decoders (zero-shot, CAR-calibrated, LoRA-SFT, constrained DPO [67]), and architecture-matched language-free (No-LLM) FiLM. Endpoints were biological-gene Top-512 DEG Spearman *ρ*, whole-transcriptome Δ log(1 + *x*) Spearman *ρ*, Top-20 direction, residual RMSE, hallmark concordance, and latency (ms), complemented by equal-cohort bootstraps and frozen-weight knowledge-graph edge ablations (*n* = 54 prompts). Zero-shot *in silico* screening tested 36 perturbations (18 KO enhancers, 6 GOF enhancers, 8 TCR/effector KO controls, 4 CAR designs) on blind DLBCL baseline GSE197268 (Patient 28) across eight programs and replicated all 36 across 12 external CD19 products (432 simulations; Supplementary Methods S4).

For clinical transfer (Supplementary Methods S5), frozen CAR-CellGemma extracted baseline composition/hallmarks (Stream 1), simulated counterfactual shifts Δ_virtual_ (Stream 2), and LoRA embeddings across 20,904 T/CAR-T and paired tumor/microenvironment metacells (Stream 3). Leave-one-cohort-out (LOCO) validation compared LinearCox, GBDT, and 3-Stream Dual-Attention multiple-instance learning (MIL) [69] against Geneformer-V2, scGPT, RandomForest, ExtraTrees, MLP, and published CAR signatures [9, 10, 71] with fold-internal Platt calibration [70]. Compartment-specific gated attention pooled Stream 3 bags of *M* metacells:

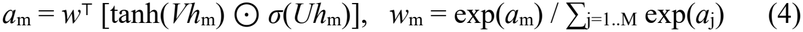

Immortal-time-guarded landmark updating [77] evaluated Day-21 and Day-35 survival (excluding 14 pre-landmark events) using DeLong [72, 73], Harrell/stratified C-index [74–76], and log-rank tests. Longitudinal auditing verified 461,690 measured follow-up T cells from 107 unseen patients (71 early; 37 Day-28 pairs) via 19,999 Holm-adjusted within-block permutations and internal-fit amplitude calibration (Supplementary Methods S6). All tests were two-sided in Python 3.12 (PyTorch 2.8, Scanpy, scikit-learn, lifelines).

## Results

### Pan-CAR 102-cohort atlas and single-pass shared-KV continuous operator

CAR-CellGemma pairs cache-preserving shared-KV LoRA adaptation of CellGemma-E4B (258 targets; 0.446% trainable parameters; hidden-state cosine = 0.999999) with bounded FiLM decoding to predict all 20,273 continuous gene shifts in ≈0.71 s within 21.75 GiB VRAM on one GPU (Figure 1a and Figure S1c). Harmonizing 102 non-overlapping human cohorts yielded 10,357,342 quality-controlled cells from 894 patients/donors (median 96.4% vocabulary coverage; Figure S1a,b and Supplementary Table S1). Figure 1b displays eight categories, with stromal cells included in “Other.” Clinical trials (52 cohorts; 7.49M cells) spanned hematologic, autoimmune, and solid-tumor immunotherapies alongside 50 preclinical CRISPR, drug, CAR-domain, and exhaustion screens (2.87M cells; Figure 1c and Table 1). Zero-leakage splitting produced 18,911 training, 2,052 validation, 4,012 Axis 1, 449 Axis 2, and 3,252 Axis 3 transitions plus 632 Axis 4 baseline patients anchored by 26 primary endpoint cohorts (529 patients; Figure 1d, Table 1, and Supplementary Table S2).

**Figure 1.**
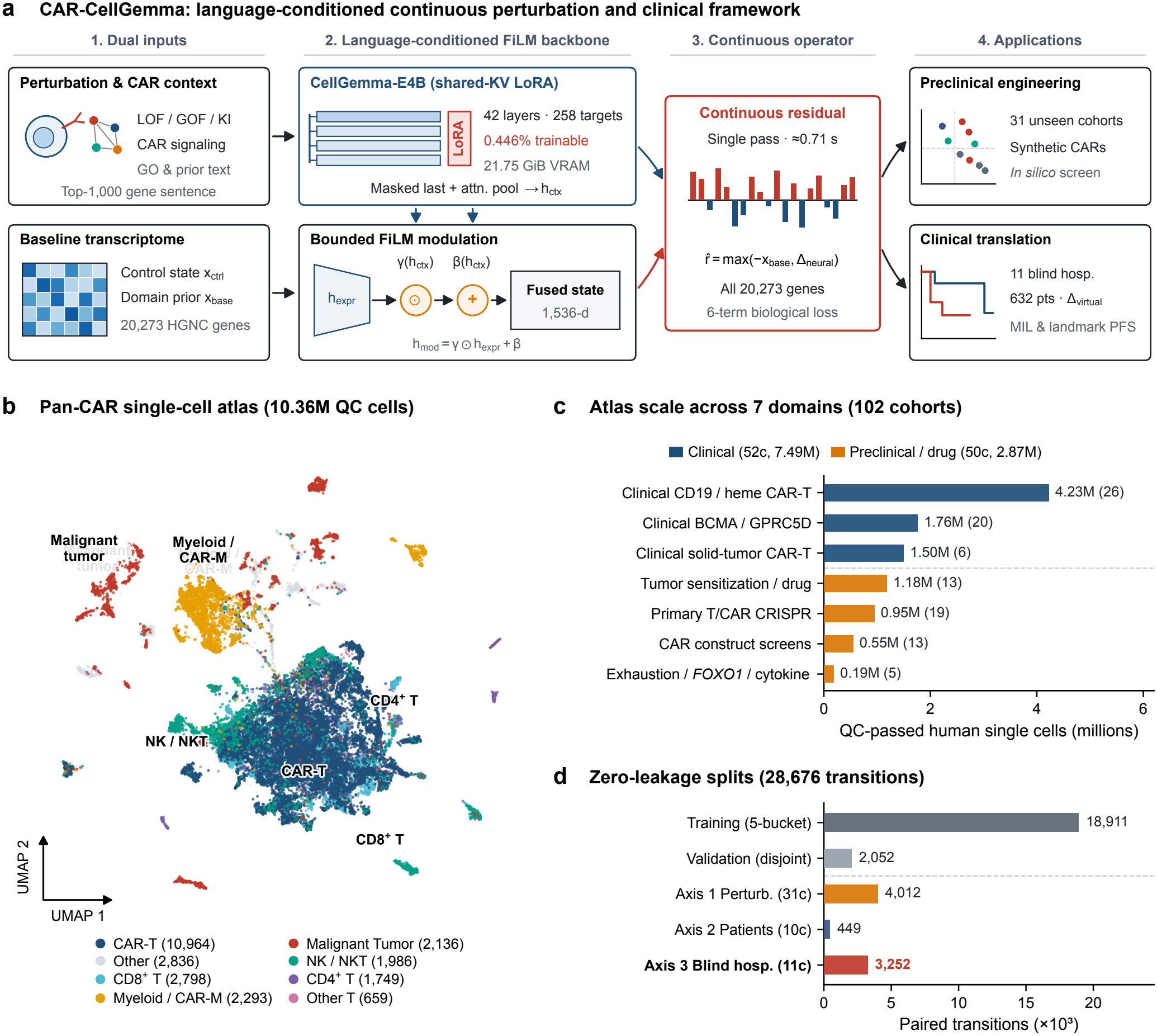
Harmonized 102-cohort pan-CAR atlas and CAR-CellGemma framework. **(a)** Shared-KV LoRA-adapted CellGemma-E4B (258 targets, 0.446% trainable parameters, 21.75 GiB VRAM) paired with bounded FiLM and single-pass 20,273-gene residual decoding (≈0.71 s). **(b)** Stratified UMAP of 25,421 cells from 102 cohorts. The eight displayed categories include “Other” (2,731 cells originally labeled “Other” and 105 stromal cells). **(c)** QC cell counts and cohort numbers across seven domains (52 clinical, navy; 50 preclinical, amber). **(d)** Four-axis zero-leakage split counts across 28,676 transitions (Axis 4 baselines in Figure 5 and Table 1).

### Continuous FiLM decoding addresses the linear-baseline and quantization barriers

Across 21 complete three-axis arms (288 transitions), CAR-CellGemma ranked first on every axis and whole-transcriptome shift fidelity (Figure 2a, Table 2, and Figure S2), achieving macro Top-512 DEG Spearman *ρ* = 0.483, whole-transcriptome Δ log(1 + *x*) *ρ* = 0.253, and Top-20 directional accuracy 0.715. On unseen perturbations (Axis 1; 31 cohorts), accuracy reached *ρ* = 0.321 (0.352 on 54 globally novel targets; 0.401 synthetic CARs, 0.376 CRISPR GOF, 0.265 cytokine/drug, 0.252 CRISPR LOF), outperforming Coexpr-SVD on 81.2% of transitions (*P* = 2.8 × 10^−10^; Figure 2b), Ridge and GEARS on 85.4% each (*P* ≤ 1.3 × 10^−9^), scGPT (FiLM) on 70.8% (*P* = 4.5 × 10^−6^), and Geneformer-V2 (FiLM) on 68.8% (*P* = 2.2 × 10^−5^). Overall, 278/288 transitions (96.5%) were positive; diagnostics for all 10 negative cases and equal-cohort bootstraps appear in Figure S4 and Supplementary Note S1.

**Figure 2.**
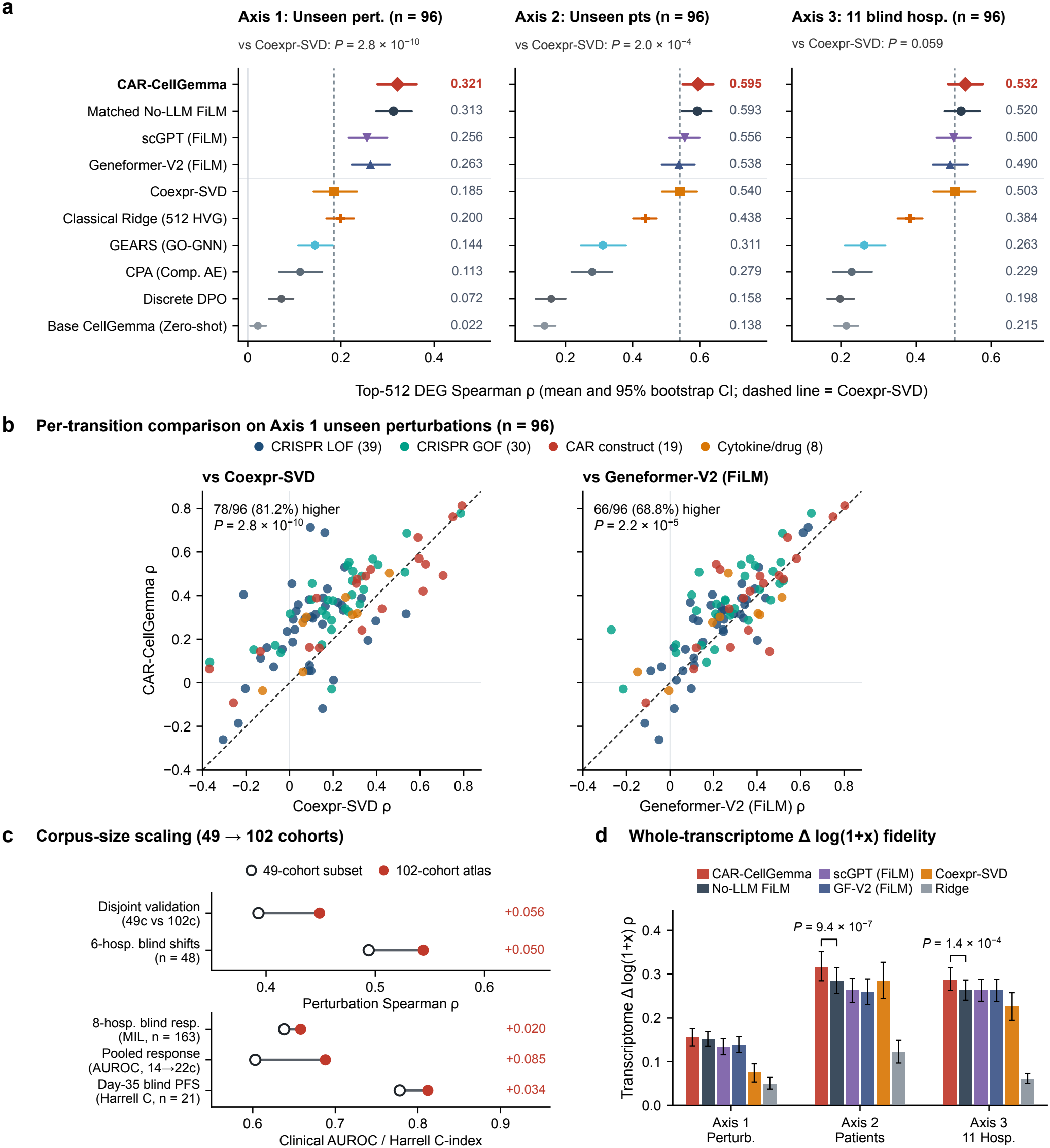
Multi-axis perturbation benchmark, corpus scaling, and whole-transcriptome fidelity across 21 arms. **(a)** Top-512 DEG Spearman *ρ* (mean, 95% CI) for 10 model families across Axes 1–3 (*n* = 96/axis; dashed line, Coexpr-SVD; paired Wilcoxon *P* versus Coexpr-SVD). **(b)** Axis 1 scatter plots vs. Coexpr-SVD (81.2% wins, *P* = 2.8 × 10^−10^) and Geneformer-V2 (FiLM) (68.8% wins, *P* = 2.2 × 10^−5^). **(c)** 49-cohort versus 102-cohort scaling across shared perturbation and clinical panels. **(d)** Whole-transcriptome Δ log(1 + *x*) Spearman *ρ* comparing CAR-CellGemma against Matched No-LLM FiLM and external baselines.

**Table 2.** Multi-axis head-to-head perturbation benchmark on identical held-out panels (*n* = 96 per axis; 288 total).

| **Model arm** | **Axis 1: Unseen pert. *ρ* (95% CI)** | **Axis 2: Unseen pts *ρ* (95% CI)** | **Axis 3: Blind hosp. *ρ* (95% CI)** | **Macro *ρ*** | **Whole Δ *ρ*** | **Top-20 Dir.** | **Lat. (ms)** |
|---|---|---|---|---|---|---|---|
| CAR-CellGemma | **0.321 (0.279–0.362)** | **0.595 (0.550–0.640)** | **0.532 (0.486–0.577)** | **0.483** | **0.253** | 0.715 | 706 |
| Matched No-LLM FiLM | 0.313 (0.276–0.352) | 0.593 (0.547–0.635) | 0.520 (0.477–0.570) | 0.475 | 0.233 | 0.736 | 223 |
| scGPT (FiLM) | 0.256 (0.217–0.299) | 0.556 (0.508–0.600) | 0.500 (0.455–0.547) | 0.437 | 0.220 | 0.715 | 8 |
| Geneformer-V2 (FiLM) | 0.263 (0.223–0.305) | 0.538 (0.487–0.585) | 0.490 (0.445–0.538) | 0.431 | 0.220 | 0.710 | 39 |
| Coexpr-SVD | 0.185 (0.141–0.235) | 0.540 (0.487–0.592) | 0.503 (0.447–0.559) | 0.409 | 0.194 | **0.744** | 25 |
| Classical Ridge (512 HVG) | 0.200 (0.169–0.228) | 0.438 (0.401–0.472) | 0.384 (0.351–0.417) | 0.340 | 0.077 | 0.500 | **<1** |
| GEARS (GO-GNN) | 0.144 (0.108–0.183) | 0.311 (0.245–0.380) | 0.263 (0.210–0.319) | 0.239 | 0.184 | 0.607 | 133 |
| CPA (Compositional AE) | 0.113 (0.067–0.160) | 0.279 (0.217–0.340) | 0.229 (0.179–0.283) | 0.207 | 0.175 | 0.574 | 112 |
| Discrete DPO (Shrunk) | 0.072 (0.045–0.098) | 0.158 (0.110–0.201) | 0.198 (0.164–0.236) | 0.143 | 0.062 | 0.255 | 18,890 |
| Base CellGemma (zero-shot) | 0.022 (0.005–0.039) | 0.138 (0.106–0.171) | 0.215 (0.182–0.247) | 0.125 | 0.061 | 0.135 | 13,714 |

*Mean Top-512 DEG Spearman ρ (1,000-resample bootstrap 95% CI), three-axis macro ρ, whole-transcriptome Δ log(1 + x) Spearman ρ (Whole Δ ρ), Top-20 directional concordance (Dir.), and latency (Lat.); bold marks column best (all 21 arms in Figure S2).*

Generalization persisted on unseen internal patients (Axis 2, *ρ* = 0.595; all benchmark comparators *P* ≤ 2.0 × 10^−4^) and 11 blind hospitals (Axis 3, *ρ* = 0.532; vs Geneformer-V2, scGPT, Ridge, GEARS, all *P* ≤ 1.8 × 10^−3^; vs Coexpr-SVD, Top-512 *P* = 0.059 and whole-transcriptome *ρ* = 0.287 vs 0.225, *P* = 8.3 × 10^−6^). Over base CellGemma (macro *ρ* = 0.125; 13.7 s) and discrete LoRA-SFT/DPO (0.105–0.143; 18.9 s), single-pass continuous decoding lifted macro *ρ* 3.4–3.9-fold (*P* ≤ 3.0 × 10^−14^) at 19–27-fold lower latency (706 ms; Figure S3c,d).

Ablations separated continuous-head geometry from language conditioning (Figure 2c,d). Matched No-LLM FiLM narrowed the Top-512 gap (macro *ρ* = 0.475 vs 0.483; *P* = 0.16–0.31), showing 102-cohort continuous FiLM outperforms the Top-512 linear baseline, whereas retaining the shared-KV language encoder significantly improved whole-transcriptome rank fidelity across 10/10 Axis 2 cohorts (0.316 vs 0.285; *P* = 9.4 × 10^−7^) and across 9/11 blind hospitals (0.287 vs 0.263; *P* = 1.4 × 10^−4^), reduced residual RMSE on every axis (*P* ≤ 0.022), and enabled open-vocabulary zero-shot conditioning. Scaling from 49 to 102 cohorts lifted disjoint validation *ρ* by 14.2% (0.393 to 0.449; Figure S3a,b) and improved shared blind hospitals, clinical response, and Day-35 survival (Figure 2c). Frozen-weight knowledge-graph ablations further exposed context-budget competition: intact edges lowered error across all 15/15 globally novel targets (RMSE 0.110 vs 0.112 scrambled, *P* = 0.041), whereas verbose hub blocks (89–104 edges in *FOXO1*/*PTPN2*) displaced domain-prior tokens under the 2,560-token cap (Supplementary Note S2).

### Whole-transcriptome fidelity across constructs, primary edits, and 11 blind hospitals

Single-transition inspection verified coherent gene-level biology across synthetic constructs, primary edits, and blind clinical care (Figure 3a–d). On an unseen PSMA CAR-macrophage *CD247* construct (GSE289201; Figure 3a), CAR-CellGemma captured target/tumor repression (*FOLH1*, *KRT81*, *ALDH1A3*) with macrophage effector induction (*MMP7*, *SPP1*, *CCL4*), reaching residual *ρ* = 0.813 (Δ *r* = 0.853, Top-20 100% vs 25% Ridge, which assigned zero to 14/20 DEGs outside 512 HVGs). Fidelity persisted on primary CAR-T *ATF1* knock-in (GSE232822; *ρ* = 0.687, Top-20 85% vs 60% Ridge; Figure 3b) and *in vivo* myeloma *SOCS1*/*ZC3H12A* knockouts (GSE302504; *ρ* = 0.714 and 0.689).

**Figure 3.**
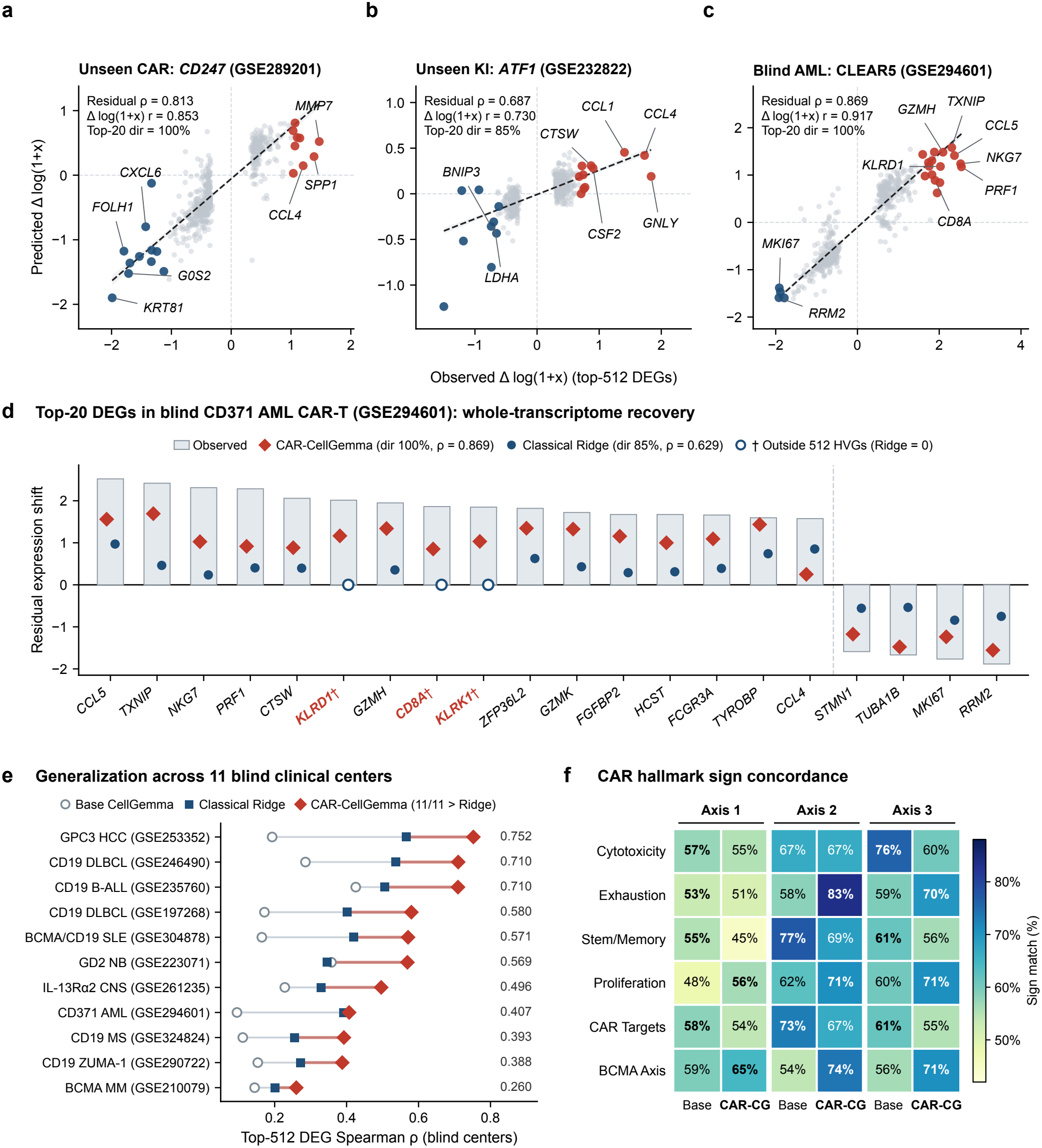
Gene- and pathway-level fidelity across synthetic CARs, primary edits, and 11 blind hospitals. (a–c) Predicted versus observed Δ log(1 + *x*) across Top-512 DEGs for unseen PSMA CAR-macrophage *CD247* (GSE289201, *ρ* = 0.813) **(a)**, primary CAR-T *ATF1* knock-in (GSE232822, *ρ* = 0.687) **(b)**, and blind CD371 AML Patient CLEAR5 (GSE294601, *ρ* = 0.869) **(c)**. **(d)** Top-20 DEG comparison for Patient CLEAR5 recovering *KLRD1*, *KLRK1*, and *CD8A* missed by 512-HVG Ridge (†). **(e)** Per-hospital Axis 3 dumbbell plot (11/11 blind centers above Base CellGemma and Ridge). **(f)** Six-module CAR hallmark sign concordance.

In blind IL-18-armored CD371 AML CAR-T Patient CLEAR5 (GSE294601; Figure 3c,d), CAR-CellGemma reconstructed infusion-to-Day-28 effector maturation (*CCL5*, *NKG7*, *PRF1*, *GZMH*, *TXNIP* up; *MKI67*, *RRM2*, *STMN1* down; *ρ* = 0.869, *r* = 0.917, Top-20 100% vs 85% Ridge), recovering NK-like receptors (*KLRD1*, *KLRK1*) and *CD8A* missed by 512-HVG Ridge. Comparable fidelity held in blind GPC3 hepatocellular carcinoma (GSE253352, *ρ* = 0.881) and CD19 DLBCL (GSE197268, *ρ* = 0.867). Across Axis 3, CAR-CellGemma outperformed base CellGemma and Ridge at all 11/11 blind centers (*ρ* = 0.260–0.752; Figure 3e) and lifted hallmark sign concordance on exhaustion (70%–83%), BCMA axis (71%–74%), and proliferation (71%; Figure 3f).

### Zero-shot CAR-T engineering uncovers a TCR quiescence artifact and reproducible filter

Zero-shot screening of 36 perturbations on blind DLBCL infusion product GSE197268 (Patient 28; Figure 4) resolved three engineering regimes (Figure 4a,c): checkpoint/exhaustion knockouts (*PDCD1*, *TIGIT*, *TOX*, *ID3* [8], *SUV39H1* [24]) suppressed exhaustion (−0.032 to −0.083); metabolic–proliferative enhancers led by *FOXO1* overexpression [23], *DNMT3A*, *PTPN2* [26], *RASA2*, *ZC3H12A*, *PRDM1*, and *CD5* elevated bioenergetics with low tonic interferon stress; and synthetic CAR constructs (4-1BBz, CD28z, CD40-41BB-z, CD40-CD28-z) drove acute cytotoxicity (+0.036 to +0.083) alongside interferon and NK-like dysfunction.

**Figure 4.**
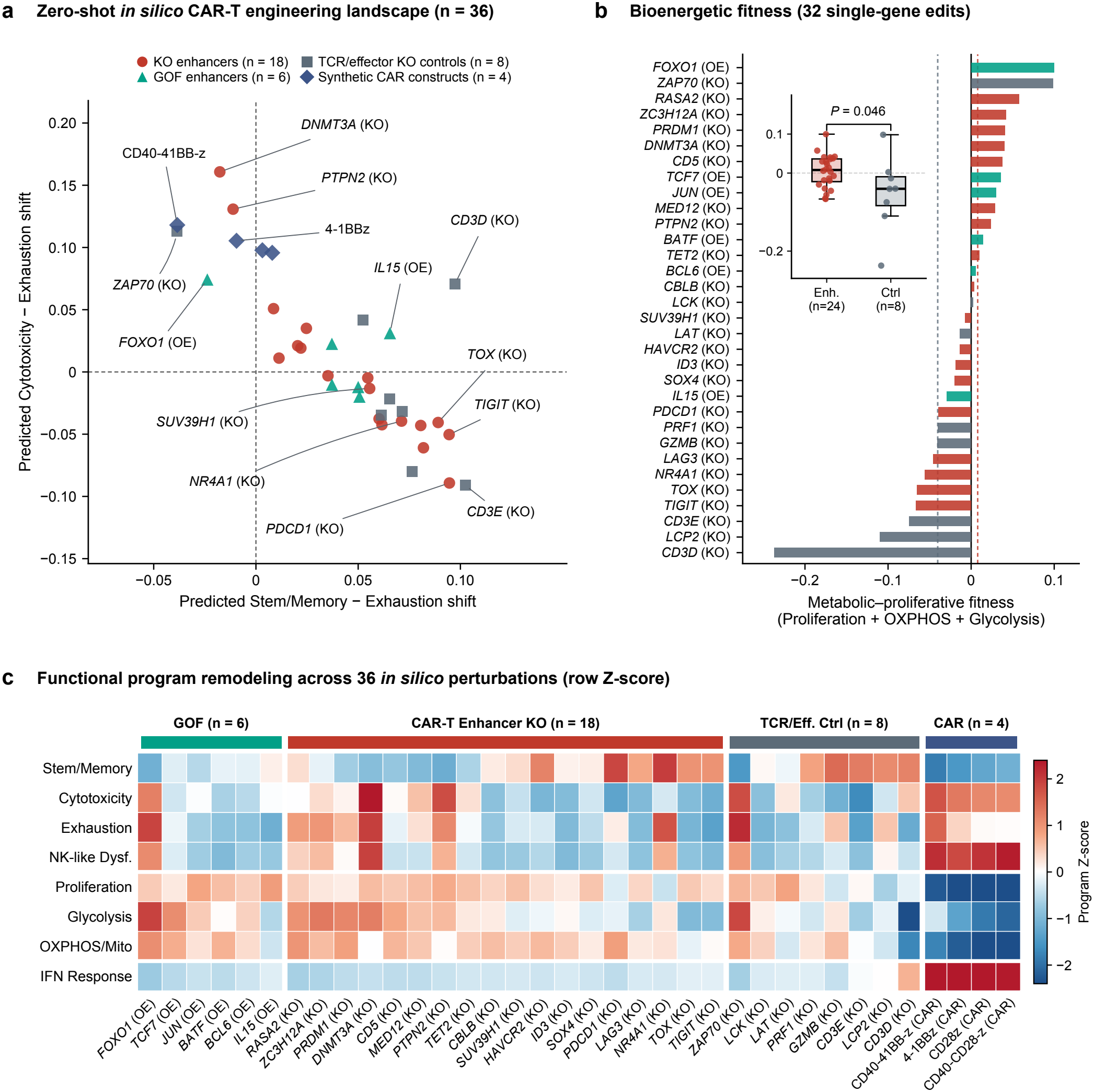
Zero-shot *in silico* CAR-T engineering screen on blind DLBCL baseline GSE197268 (*n* = 36). **(a)** Trade-off landscape of Stem/Memory minus Exhaustion versus Cytotoxicity minus Exhaustion across 18 KO enhancers, 6 GOF enhancers, 8 TCR/effector controls, and 4 synthetic CAR constructs (Patient 28). **(b)** Ranked composite metabolic–proliferative fitness across 32 edits; inset compares 24 enhancers (+0.008) with 8 controls (−0.040; *P* = 0.046). **(c)** Row-standardized Z-score heatmap across eight functional programs.

Crucially, proximal TCR knockout controls (*CD3D*, *CD3E*, *LCP2*) arrested activation, depressing exhaustion alongside effector programs and falsely placing *CD3E* (+0.102) and *CD3D* (+0.097) atop single-axis Stem/Memory minus Exhaustion (24 enhancers vs 8 controls, *P* = 0.12). Because this quiescence artifact caused glycolytic and cytolytic collapse (*CD3D* glycolysis −0.167; *CD3E* cytotoxicity −0.175), composite metabolic–proliferative fitness (Proliferation + OXPHOS/Mito + Glycolysis; median +0.008 vs −0.040, *P* = 0.046; Figure 4b) paired with low tonic interferon stress (*P* = 0.026; Figure 4c) separated enhancers from controls. Replicating all 36 perturbations zero-shot across 12 external CD19 infusion products (432 simulations; Figure S5 and Supplementary Note S3) reproduced higher enhancer fitness in 11/12 products, lower tonic interferon in 12/12 products, and concordant edit rankings (median *ρ* = 0.650 across 32 edits).

### Outcome-unsupervised clinical stratification, landmark survival, and 107-patient audit

Transferring frozen CAR-CellGemma representations (0% perturbation-stage outcome exposure) to 632 baseline patients under strict LOCO validation ranked first across pooled response, blind complete response, and four-disease survival (Figure 5, Table 3, and Figure S6). Across 22 response cohorts (*n* = 439), Full LinearCox led all 19 models (AUROC 0.688, AUPRC 0.793, Platt slope 0.971; 0.690 excluding 11 TCE patients), outperforming composition alone (+0.128, DeLong *P* = 8.8 × 10^−8^), RandomForest (*P* = 0.041), ExtraTrees (*P* = 0.0024), and Geneformer-V2 (*P* = 7.5 × 10^−4^); equal-dimension substitution added +0.104 pooled AUROC (Supplementary Note S4). Across 12 blind responder hospitals (*n* = 262; Figure 5a), CAR-CellGemma (AUROC 0.677/0.670) outperformed composition alone (*P* = 0.041) and individual previously published signatures (*P* ≤ 0.028) without differing significantly from scGPT, RandomForest, or ExtraTrees (*P* ≥ 0.061), separating responders across DLBCL, B-ALL, GD2 CAR-NKT neuroblastoma [6], and myeloma TCE [60] (Figure 5b). On blind complete response (8 centers, *n* = 126), Stream 1 + Δ_virtual_ LinearCox ranked #1 (AUROC 0.603; 0.635 in B-cell/myeloma, Platt slope 1.007, *P* = 0.044 vs composition). For baseline PFS/EFS (*n* = 242), CAR-CellGemma led blind GBM [7] (Harrell C = 0.609), all blind centers (0.585), and pooled cohorts (0.572).

**Figure 5.**
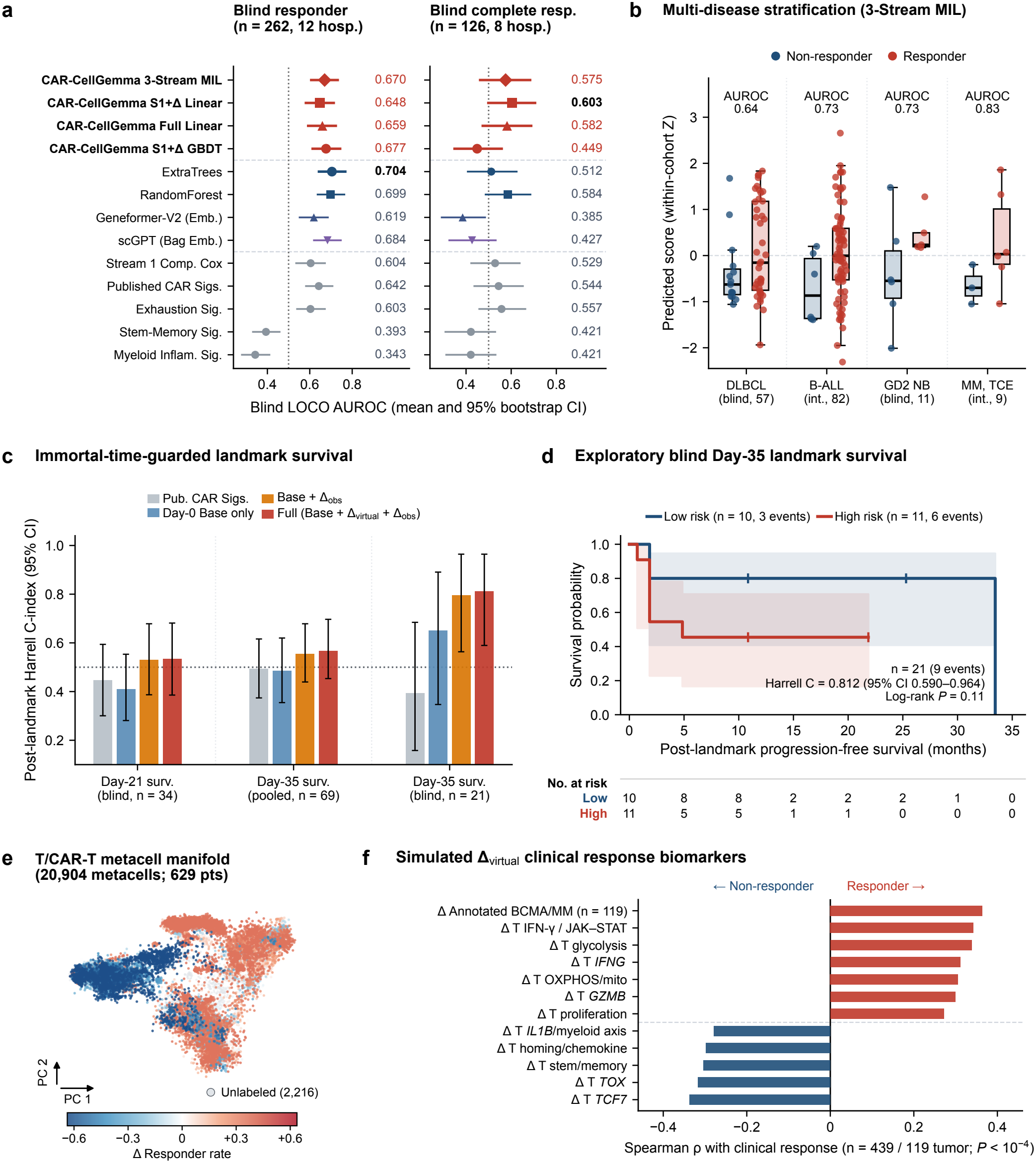
Cross-hospital clinical stratification, landmark survival, and interpretability (*n* = 632 patients). **(a)** Blind external LOCO AUROC forest plots across 12 responder hospitals (*n* = 262) and 8 complete-response hospitals (*n* = 126). **(b)** Within-cohort 3-Stream MIL scores across DLBCL, B-ALL, GD2 CAR-NKT neuroblastoma, and myeloma TCE. **(c)** Immortal-time-guarded post-landmark Harrell C-index across Day-21 blind (*n* = 34), Day-35 pooled (*n* = 69), and Day-35 blind (*n* = 21) survival. **(d)** Exploratory blind Day-35 Kaplan–Meier curves (*n* = 21, 9 events; C = 0.812, log-rank *P* = 0.11). **(e)** PC1–PC2 manifold of 20,904 baseline T/CAR-T metacells colored by local responder enrichment. **(f)** Twelve verified Stream 2 Δ_virtual_ clinical response biomarkers (*n* = 439; BH *q* ≤ 1.3 × 10^−4^).

**Table 3.**
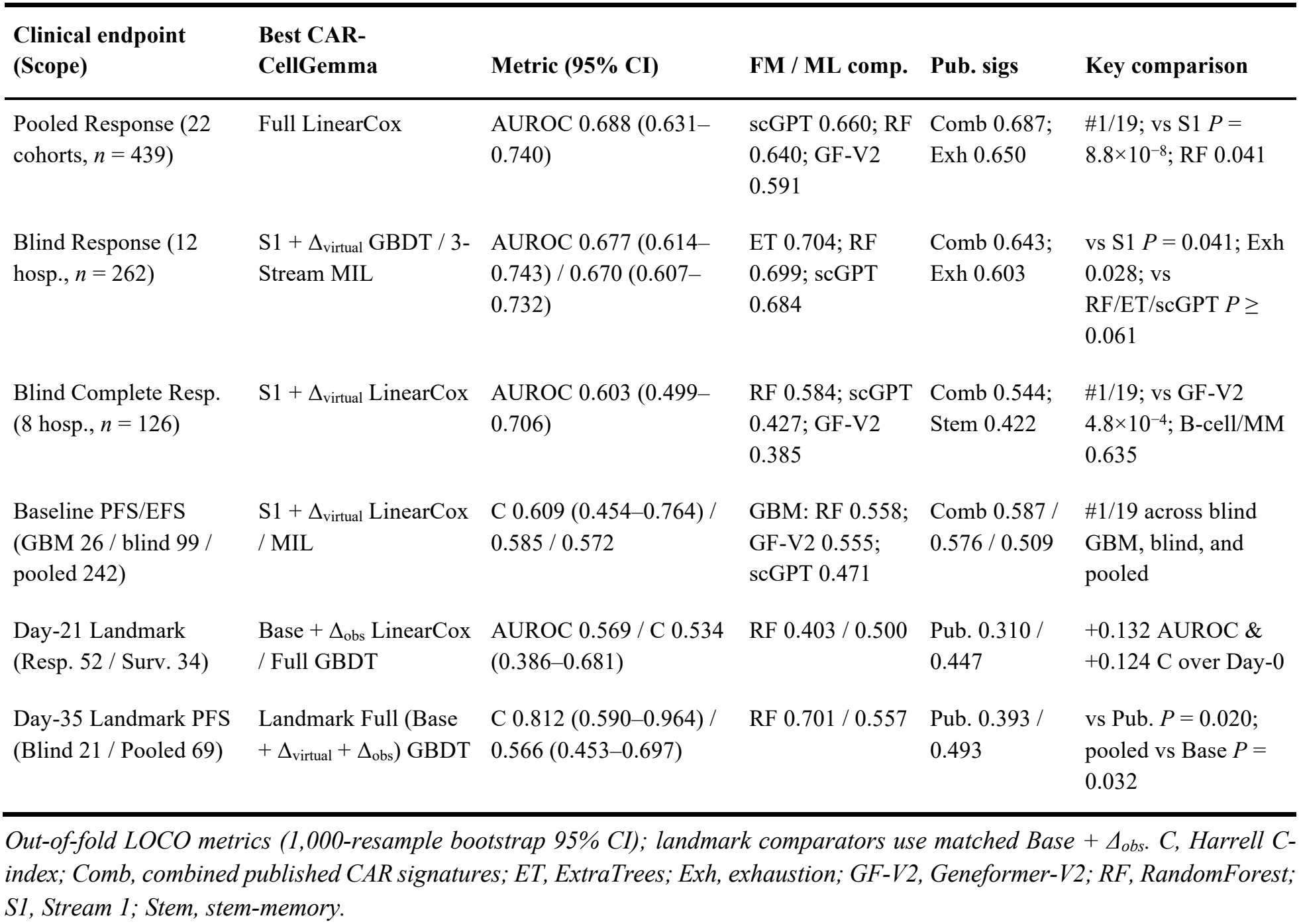
Cross-hospital clinical response, complete response, four-disease survival, and landmark PFS under LOCO validation.

Under immortal-time-guarded landmark updating [77] (249 pairs; Figure 5c,d), Day-21 updating lifted blind response AUROC to 0.569 and survival C to 0.534. At Day 35, exploratory Landmark Full GBDT lifted pooled survival C from 0.486 to 0.566 (*n* = 69, 29 events; *P* = 0.032) and achieved blind Harrell C = 0.812 (95% CI 0.590–0.964, *n* = 21, 9 events; disease-stratified C = 0.722; vs 0.795 Base + Δ_obs_ and 0.393 published signatures, *P* = 0.020; KM 3/10 vs 6/11 events, log-rank *P* = 0.11). Across 20,904 baseline T/CAR-T metacells (Figure 5e) and 439 patients (Figure 5f), Stream 2 Δ_virtual_ converged independently on all 12 screen-prioritized biomarkers (BH *q* ≤ 1.3 × 10^−4^): responders mounted stronger predicted *GZMB*, *IFNG*/JAK–STAT, BCMA-axis, glycolysis, OXPHOS, and proliferation shifts with restrained *TOX*, IL-1β/myeloid inflammation, and differentiation from *TCF7*^+^ memory pools.

Direct auditing across 461,690 measured follow-up T cells from 107 unseen patients (71 early; 37 Day-28 pairs; Figure S7) verified patient-specific five-program MAE in early expansion (*n* = 68, 0.287 vs 0.298 mismatched peers, Holm *P* = 0.0443; whole-transcriptome *ρ* = 0.352, patient specificity *P* = 5 × 10^−5^; five-program change *ρ* = 0.48–0.78) and Day-28 homeostasis (*n* = 36, 0.184 vs 0.223, Holm *P* = 0.0002). Because scale-invariant ranking losses inflated raw bulk variance (uncalibrated early RMSE 0.2251 vs 0.1710 carry-forward), internal-fit single-parameter scaling (0.466) reduced external early RMSE to 0.1543 (outperforming carry-forward in 6/7 groups, *P* = 0.0469; combined with regression-to-mean baseline: 0.1409 vs 0.1435, leave-study-out *P* = 0.0156), while Day-28 homeostatic RMSE matched baseline (0.1115 vs 0.1114) alongside sharp patient-specific matching (Supplementary Note S4).

## Discussion and conclusion

Resolving primary-immune perturbation generalization requires changing decoding geometry rather than scaling autoregressive text generation. Recent benchmarks showed deep perturbation models rarely outperform linear baselines [36, 37] and struggle across primary immune contexts where diversity outweighs scale [38, 39], while CellGemma audits exposed Top-1,000 truncation, ∼19,000-gene zero-clamping, and slow decoding [41, 42]. Re-architecting CellGemma-E4B into a single-pass continuous residual operator resolves all three bottlenecks: 102-cohort bounded FiLM outperforms the Top-512 linear baseline, while retaining the shared-KV language encoder sharpens whole-transcriptome rank fidelity across 10/10 internal cohorts and 9/11 blind hospitals, reduces novel-target error, and enables open-vocabulary construct design. Extending single-GPU adaptation such as SpatialPEFT [78] to shared-KV backbones, our LoRA primitive runs 432 multi-product screens in ∼5 min on one GPU, enabling local inference and soft-verifier feedback paralleling rbio1 [79].

Unifying preclinical screens and patient cohorts bridges descriptive atlases (ImmunoCAR Atlas [14]) and tumor-priming frameworks (LeukoFlux [29]). Essential TCR knockout controls revealed why single-axis anti-exhaustion metrics misclassify activation arrest—mirroring wet-lab proof that constitutive *BACH2* locks CAR-T cells into quiescence until dynamically tuned [80]. Requiring composite metabolic–proliferative fitness with low tonic interferon stress resolves this artifact, aligning with *NR4A1*–*SOCS3* mitochondrial persistence [81], *FOXO1* memory programming [23, 64], CRISPR potency modifiers [24, 26, 27, 66], and calibrated type I interferon priming [82], and converging on all 12 clinical counterfactual biomarkers.

Clinically, static baselines converged on a shared ceiling across all 19 models (AUROC ≈0.64–0.70; Harrell C ≈0.57–0.61), matching supervised multicenter predictors including pan-hematologic CAR-T panels [19], SCORPIO [83], and COMPASS [18]. Reaching this frontier without perturbation-stage outcome supervision avoids overfitting, while exploratory Day-35 landmark updating [77] complements dynamic circulating-tumor-DNA monitoring [84]. Direct 107-patient verification operationalizes the CERTAINTY virtual-twin vision [85] while confirming primary-immune decoupling between pathway concordance and shift amplitude [38].

Our diagnostics distill three design principles and limitations: degree-capped knowledge-graph summarization is required to avoid hub-gene context competition (*FOXO1*, *PTPN2*); bulk-amplitude regularization alongside ranking losses will calibrate variance directly; and bone-marrow multiple myeloma (GSE210079) shows the most pronounced tissue-specific limitation, motivating expansion with paired TCR-seq, CITE-seq, CAR-NK, and marrow cohorts. In conclusion, CAR-CellGemma provides an open, single-GPU framework uniting continuous perturbation prediction, quiescence-guarded *in silico* engineering, and dynamically updated clinical stratification.

## Author Contributions

Conceptualization: R.L., R.Z., M.C., D.C.; Data curation, Formal analysis, Investigation: R.L., C.Z., G.Z., G.X., K.L.; Funding acquisition: R.L., R.Z., M.C., D.C.; Methodology, Software, Visualization: R.L., C.Z., G.Z.; Project administration, Resources, Supervision: R.Z., M.C., D.C.; Validation: R.L., G.X., K.L.; Writing – original draft: R.L.; Writing – review and editing: all authors. All authors approved the final manuscript.

## Acknowledgements

Supported by the National Natural Science Foundation of China (Grant Nos. 824B2086 and 82600022) and the China Postdoctoral Science Foundation (Grant No. 2026M804321). Funders had no role in study design, analysis, or manuscript preparation.

## Data and Code Availability

All 102 public human cohorts are available via GEO, ArrayExpress, Broad Single Cell Portal, and Zenodo (Supplementary Table S1). Scripts and summary tables are on GitHub (https://github.com/Lings01/CAR-CellGemma; MIT License; Zenodo archival upon acceptance); frozen weights and vocabulary are on Hugging Face (https://huggingface.co/Rongsong/CAR-CellGemma; Apache 2.0 License) for CellGemma-E4B. Secondary analyses used exclusively public de-identified datasets under published ethics approvals.

## Notes

### Competing Interest Statement

The authors have declared no competing interest.

### Summary of Updates

We substantially revised the manuscript and expanded the CAR-CellGemma atlas from 49 to 102 human single-cell cohorts, comprising over 10.3 million cells and 28,676 paired transitions. We extended the benchmarking framework, strengthened cross-cohort validation, and expanded clinical outcome analyses from 446 to 632 patients. Additional analyses address longitudinal transcriptional remodeling, model interpretability, and computational efficiency. We also updated the figures, supplementary materials, and references to improve clarity and reproducibility. We sincerely thank Dr. Anna Gurevich-Shapiro and her colleagues for making their valuable CAR-T cohort (GSE267097) publicly available and for bringing the citation omission to our attention. The corresponding reference to Gurevich-Shapiro et al. (Cancer Research, 2025) has been added to the revised manuscript.

## References

1. Haradhvala, N. J. et al. Distinct cellular dynamics associated with response to CAR-T therapy for refractory B cell lymphoma. Nat. Med. (2022). 10.1038/s41591-022-01959-0.

2. Bai, Z. et al. Single-cell CAR T atlas reveals type 2 function in 8-year leukaemia remission. Nature (2024). 10.1038/s41586-024-07762-w.

3. Rade, M. et al. A longitudinal single-cell atlas to predict outcome and toxicity after BCMA-directed CAR T cell therapy in multiple myeloma. Cancer Cell (2025). 10.1016/j.ccell.2025.10.014.

4. Steffin, D. et al. Interleukin-15-armoured GPC3 CAR T cells for patients with solid cancers. Nature (2025). 10.1038/s41586-024-08261-8.

5. Wang, W. et al. BCMA-CD19 compound CAR T cells for systemic lupus erythematosus: a phase 1 open-label clinical trial. Ann. Rheum. Dis. (2024). 10.1136/ard-2024-225785.

6. Heczey, A. et al. Anti-GD2 CAR-NKT cells in relapsed or refractory neuroblastoma. Nat. Med. (2023). 10.1038/s41591-023-02363-y.

7. Brown, C. E. et al. Locoregional delivery of IL-13Rα2-targeting CAR-T cells in recurrent high-grade glioma: a phase 1 trial. Nat. Med. (2024). 10.1038/s41591-024-02875-1.

8. Good, C. R. et al. An NK-like CAR T cell transition in CAR T cell dysfunction. Cell 184, 6081–6100 (2021). 10.1016/j.cell.2021.11.015.

9. Deng, Q. et al. Characteristics of anti-CD19 CAR T cell infusion products associated with efficacy and toxicity in patients with large B cell lymphomas. Nat. Med. (2020). 10.1038/s41591-020-1061-7.

10. Jain, M. D. et al. Tumor interferon signaling and suppressive myeloid cells are associated with CAR T-cell failure in large B-cell lymphoma. Blood 137, 2621–2633 (2021). 10.1182/blood.2020007445.

11. Dhodapkar, K. M. et al. Changes in bone marrow tumor and immune cells correlate with durability of remissions following BCMA CAR T therapy in myeloma. Blood Cancer Discov. (2022). 10.1158/2643-3230.BCD-22-0018.

12. Da Vià, M. C. et al. Homozygous BCMA gene deletion in response to anti-BCMA CAR T cells in a patient with multiple myeloma. Nat. Med. (2021). 10.1038/s41591-021-01245-5.

13. Lee, H. et al. Mechanisms of antigen escape from BCMA- or GPRC5D-targeted immunotherapies in multiple myeloma. Nat. Med. (2023). 10.1038/s41591-023-02491-5.

14. Jain, K. et al. ImmunoCAR Atlas: a pan-immune single-cell resource for dissecting CAR-T therapy response across patient cohorts. bioRxiv (2026). 10.64898/2026.11.23.768526.

15. Mao, Y. et al. Phenotype prediction from single-cell RNA-seq data using attention-based neural networks. Bioinformatics 40, btae067 (2024). 10.1093/bioinformatics/btae067.

16. Sinha, S. et al. PERCEPTION predicts patient response and resistance to treatment using single-cell transcriptomics of their tumors. *Nat*. Cancer (2024). 10.1038/s43018-024-00756-7.

17. Young, J. et al. CellPhenoX: an explainable machine learning method for identifying cell phenotypes to predict clinical outcomes from single-cell multi-omics. Adv. Sci. (2025). 10.1002/advs.202503289.

18. Shen, W. et al. Generalizable AI predicts immunotherapy outcomes across cancers and treatments. Nat. Med. (2026). 10.1038/s41591-026-04502-7.

19. Chen, G. M. et al. Predictive biomarkers of response to chimeric antigen receptor (CAR) T-cell therapy for pan-haematologic cancer. *Nat*. Biomed. Eng. 10, 803–814 (2026). 10.1038/s41551-026-01633-7.

20. Shifrut, E. et al. Genome-wide CRISPR screens in primary human T cells reveal key regulators of immune function. Cell 175, 1958–1971 (2018). 10.1016/j.cell.2018.10.024.

21. Schmidt, R. et al. CRISPR activation and interference screens decode stimulation responses in primary human T cells. Science 375, eabj4008 (2022). 10.1126/science.abj4008.

22. Blaeschke, F. et al. Modular pooled discovery of synthetic knockin sequences to program durable cell therapies. Cell 186, 4216–4234 (2023). 10.1016/j.cell.2023.08.013.

23. Doan, A. E. et al. FOXO1 is a master regulator of memory programming in CAR T cells. Nature 629, 211–218 (2024). 10.1038/s41586-024-07300-8.

24. López-Cobo, S. et al. SUV39H1 ablation enhances long-term CAR T function in solid tumors. Cancer Discov. 14, 130–141 (2024). 10.1158/2159-8290.CD-22-1350.

25. Castellanos-Rueda, R. et al. Dissecting the role of CAR signaling architectures on T cell activation and persistence using pooled screening and single-cell sequencing. Sci. Adv. 11, eadp4008 (2025). 10.1126/sciadv.adp4008.

26. Du, X. et al. Targeting PTPN2 enhances human CAR T cell efficacy and the development of long-term memory in mouse xenograft models. Sci. Transl. Med. 17, eadk0627 (2025). 10.1126/scitranslmed.adk0627.

27. Knudsen, N. H. et al. In vivo CRISPR screens identify modifiers of CAR T cell function in myeloma. Nature (2025). 10.1038/s41586-025-09489-8.

28. Wang, E. et al. Predicting transcriptional responses to diverse perturbations with CellGemma. bioRxiv (2026). 10.64898/2026.12.02.770332.

29. Bayindir, Y. LeukoFlux: zero-shot perturbation modeling for drug sensitivity and CAR-T priming in AML. bioRxiv (2026). 10.64898/2026.12.09.772087.

30. Theodoris, C. V. et al. Transfer learning enables predictions in network biology. Nature 618, 616–624 (2023). 10.1038/s41586-023-06139-9.

31. Cui, H. et al. scGPT: toward building a foundation model for single-cell multi-omics using generative AI. Nat. Methods 21, 1470–1480 (2024). 10.1038/s41592-024-02201-0.

32. Hao, M. et al. Large-scale foundation model on single-cell transcriptomics. Nat. Methods 21, 1481–1491 (2024). 10.1038/s41592-024-02305-7.

33. Rosen, Y. et al. Universal cell embedding provides a foundation model for cell biology. Nature (2026). 10.1038/s41586-026-10689-z.

34. Roohani, Y., Huang, K. & Leskovec, J. Predicting transcriptional outcomes of novel multigene perturbations with GEARS. Nat. Biotechnol. 42, 927–935 (2024). 10.1038/s41587-023-01905-6.

35. Lotfollahi, M. et al. Predicting cellular responses to complex perturbations in high-throughput screens. Mol. Syst. Biol. 19, e11517 (2023). 10.15252/msb.202211517.

36. Ahlmann-Eltze, C., Huber, W. & Anders, S. Deep-learning-based gene perturbation effect prediction does not yet outperform simple linear baselines. Nat. Methods (2025). 10.1038/s41592-025-02772-6.

37. Viñas Torné, R., et al. Systema: a framework for evaluating genetic perturbation response prediction beyond systematic variation. Nat. Biotechnol. 44, 1050–1059 (2026). 10.1038/s41587-025-02777-8.

38. Lee, C. & Ryu, J. Y. Toward immune virtual cells: an immune-aware benchmark of perturbation-prediction generalization. Brief. Bioinform. 27, bbag664 (2026). 10.1093/bib/bbag664.

39. Dibaeinia, P. et al. Virtual cells need context, not just scale. bioRxiv (2026). 10.64898/2026.02.04.703804.

40. Rizvi, S. A. et al. Scaling large language models for next-generation single-cell analysis. bioRxiv (2025). 10.1101/2025.04.14.648850.

41. Pham, T. L., Nguyen, D. K. & Dinh, P. D. D. Out-of-distribution audit and post-hoc calibration of the CellGemma single-cell foundation model. bioRxiv (2026). 10.64898/2026.12.06.771668.

42. Chai, Z. & Karniadakis, G. E. Asking the cell-response language model CellGemma: prompt coverage, specificity and inference cost. bioRxiv (2026). 10.64898/2026.12.11.773294.

43. Hu, E. J. et al. LoRA: low-rank adaptation of large language models. Int. Conf. Learn. Represent. (ICLR) (2022).

44. Perez, E., Strub, F., de Vries, H., Dumoulin, V. & Courville, A. FiLM: visual reasoning with a general conditioning layer. Proc. AAAI Conf. Artif. Intell. 32, 3942–3951 (2018).

45. Li, X. et al. A single-cell atlas of CD19 chimeric antigen receptor T cells. Cancer Cell (2023). 10.1016/j.ccell.2023.08.015.

46. Cheloni, G. et al. Durable response to CAR T is associated with elevated activation and clonotypic expansion of the cytotoxic native T cell repertoire. Nat. Commun. (2025). 10.1038/s41467-025-59904-x.

47. Frede, J. et al. The endogenous T cell landscape is reshaped by CAR-T cell therapy and predicts treatment response in multiple myeloma. Leukemia (2025). 10.1038/s41375-025-02766-5.

48. Guerrero-Murillo, M. et al. Integrative single-cell multi-omics of CD19-CARpos and CARneg T cells suggest drivers of immunotherapy response in B cell neoplasias. Cell Rep. Med. (2024). 10.1016/j.xcrm.2024.101803.

49. Good, Z. et al. Post-infusion CAR T_Reg_ cells identify patients resistant to CD19-CAR therapy. Nat. Med. (2022). 10.1038/s41591-022-01960-7.

50. Gurevich-Shapiro, A. et al. Distinct cellular and molecular patterns in pretreatment peripheral blood are associated with CAR T-cell outcomes in diffuse large B-cell lymphoma. Cancer Res. (2025). 10.1158/0008-5472.CAN-25-3596.

51. Ledergor, G. et al. CD4^+^ CAR T-cell exhaustion associated with early relapse of multiple myeloma after BCMA CAR T-cell therapy. Blood Adv. (2024). 10.1182/bloodadvances.2023012416.

52. Yang, Y. et al. Reconstitution of the multiple myeloma microenvironment following lymphodepletion with BCMA CAR-T therapy. Clin. Cancer Res. (2024). 10.1158/1078-0432.CCR-24-0352.

53. Jordana-Urriza, L. et al. Single-cell multiomics reveals regulatory mechanisms of CAR T-cell persistence and dysfunction in multiple myeloma. Blood Neoplasia (2026). 10.1016/j.bneo.2026.100203.

54. Rabilloud, T. et al. Single-cell profiling identifies pre-existing CD19-negative subclones in a B-ALL patient with CD19-negative relapse after CAR-T therapy. Nat. Commun. (2021). 10.1038/s41467-021-21168-6.

55. Frigault, M. J. et al. Anakinra prophylaxis for chimeric antigen receptor T-cell therapy-associated toxicity in large B-cell lymphoma. Blood Adv. (2025). 10.1182/bloodadvances.2024015161.

56. Geyer, M. B. et al. Phase 1 trial of IL-18-armored CD371-targeted CAR T cells in patients with relapsed or refractory acute myeloid leukemia. Blood (2025). 10.1182/blood.2025029532.

57. Wang, L. D. et al. Single-cell transcriptomic profiling of IL-13Rα2 CAR T-cell therapy in pediatric central nervous system tumors (NCT04510051). Gene Expression Omnibus (2025), accession GSE261235.

58. Fischbach, F. et al. Single-cell transcriptomic profiling of CD19 CAR T-cell therapy in multiple sclerosis. Gene Expression Omnibus (2026), accession GSE324824.

59. Yu, X. et al. Comparison of axicabtagene ciloleucel and tisagenlecleucel patient CAR-T cell products by single-cell RNA sequencing. J. Immunother. Cancer (2025). 10.1136/jitc-2025-011807.

60. Friedrich, M. J. et al. Clonal T cell dynamics and antigen escape in bispecific T cell engager therapy of multiple myeloma. Cancer Cell 41, 711–725 (2023). 10.1016/j.ccell.2023.02.008.

61. Freeburg, N. F. et al. The critical role of the endogenous immune compartment after CAR T cell therapy in recurrent GBM. Cell (2026). 10.1016/j.cell.2026.05.026.

62. Lee, H. et al. Multimodal antigenic escape to GPRC5D-targeted T cell engagers in multiple myeloma. Nat. Med. (2026). 10.1038/s41591-025-04175-8.

63. Braun, T. et al. Multiomic profiling of T cell lymphoma after therapy with anti-BCMA CAR T cells and GPRC5D-directed bispecific antibody. Nat. Med. (2025). 10.1038/s41591-025-03499-9.

64. Chan, J. D. et al. FOXO1 enhances CAR T cell stemness, metabolic fitness and efficacy. Nature 629, 201–210 (2024). 10.1038/s41586-024-07242-1.

65. Cano-Gamez, E. et al. Single-cell transcriptomics identifies an effectorness gradient shaping the response of CD4^+^ T cells to cytokines. Nat. Commun. 11, 1801 (2020). 10.1038/s41467-020-15543-y.

66. Zhu, R. et al. Genome-scale perturb-seq in primary human CD4^+^ T cells maps context-specific regulators of T cell programs and human immune traits. Cell (2026). 10.1016/j.cell.2026.08.002.

67. Rafailov, R. et al. Direct preference optimization: your language model is secretly a reward model. Adv. Neural Inf. Process. Syst. (NeurIPS) 36, 53728–53741 (2023).

68. Lotfollahi, M., Wolf, F. A. & Theis, F. J. scGen predicts single-cell perturbation responses. Nat. Methods 16, 715–721 (2019). 10.1038/s41592-019-0494-8.

69. Ilse, M., Tomczak, J. & Welling, M. Attention-based deep multiple instance learning. Proc. 35th Int. Conf. Mach. Learn. (ICML) 80, 2127–2136 (2018).

70. Platt, J. C. Probabilistic outputs for support vector machines and comparisons to regularized likelihood methods. In Advances in Large Margin Classifiers 61–74 (MIT Press, 1999).

71. Fraietta, J. A. et al. Determinants of response and resistance to CD19 chimeric antigen receptor (CAR) T cell therapy of chronic lymphocytic leukemia. Nat. Med. 24, 563–571 (2018). 10.1038/s41591-018-0010-1.

72. DeLong, E. R., DeLong, D. M. & Clarke-Pearson, D. L. Comparing the areas under two or more correlated receiver operating characteristic curves: a nonparametric approach. Biometrics 44, 837–845 (1988).

73. Sun, X. & Xu, W. Fast implementation of DeLong’s algorithm for comparing the areas under correlated receiver operating characteristic curves. IEEE Signal Process. Lett. 21, 1389–1393 (2014). 10.1109/LSP.2014.2337313.

74. Harrell, F. E. Jr, Califf, R. M., Pryor, D. B., Lee, K. L. & Rosati, R. A. Evaluating the yield of medical tests. JAMA 247, 2543–2546 (1982).

75. Cox, D. R. Regression models and life-tables. J. R. Stat. Soc. B 34, 187–220 (1972).

76. Breslow, N. Covariance analysis of censored survival data. Biometrics 30, 89–99 (1974).

77. Anderson, J. R., Cain, K. C. & Gelber, R. D. Analysis of survival by tumor response. J. Clin. Oncol. 1, 710–719 (1983).

78. Zou, X. & Lei, X. SpatialPEFT: a parameter-efficient fine-tuning framework for spatial transcriptomics foundation models. Bioinformatics 42, btag503 (2026). 10.1093/bioinformatics/btag503.

79. Istrate, A.-M. et al. rbio1 – training scientific reasoning LLMs with biological world models as soft verifiers. bioRxiv (2025). 10.1101/2025.08.18.670981.

80. Chang, T.-C. et al. BACH2 regulates T cell lineage state to enhance CAR T cell function. Nat. Immunol. 27, 413–424 (2026). 10.1038/s41590-025-02391-5.

81. Zhou, L. et al. In vivo CAR-T double knockout screen maps synergistic antitumour gene pairs. Nature 659, 1122–1132 (2026). 10.1038/s41586-026-10956-z.

82. Tang, E. et al. Low-strength type I interferon signaling promotes CAR T-cell treatment efficacy. Cancer Immunol. Res. 14, 1292–1306 (2026). 10.1158/2326-6066.CIR-25-0691.

83. Yoo, S.-K. et al. Prediction of checkpoint inhibitor immunotherapy efficacy for cancer using routine blood tests and clinical data. Nat. Med. 31, 869–880 (2025). 10.1038/s41591-024-03398-5.

84. Hosoya, H. et al. Deciphering response dynamics and treatment resistance from circulating tumor DNA after CAR T-cells in multiple myeloma. Nat. Commun. 16, 1824 (2025). 10.1038/s41467-025-56486-6.

85. Reiche, K. et al. Virtual twins for personalised CAR T-cell therapy in myeloma. Lancet Haematol. 12, e490–e491 (2025). 10.1016/S2352-3026(25)00170-X.

