## Supplemental Information for "CAR-CellGemma: single-pass continuous perturbation decoding unifies CAR-T engineering and clinical stratification"

#### Supplementary Methods

##### Supplementary Methods S1. Pan-CAR 102-cohort atlas curation, quality control, and lineage harmonization

All 102 public *Homo sapiens* whole-transcriptome single-cell RNA sequencing (scRNA-seq) cohorts were compiled from Gene Expression Omnibus (GEO), ArrayExpress, Broad Single Cell Portal, and Zenodo (complete catalog in Supplementary Table S1). The 52 clinical cohorts (7,490,936 quality-controlled cells) comprised 26 CD19-, CD20/CD22-, and CD371-directed trials in hematologic malignancies and autoimmune diseases (4.23 million cells), 20 BCMA- and GPRC5D-directed trials in multiple myeloma and systemic lupus erythematosus (1.76 million cells; including two BCMA/GPRC5D bispecific T-cell engager [TCE] studies verified by TCE-excluded sensitivity analysis), and six solid-tumor trials spanning glioblastoma (GBM), pediatric central nervous system (CNS) tumors, neuroblastoma (including one GD2 CAR-NKT trial), and hepatocellular carcinoma (HCC; 1.50 million cells). The 50 non-overlapping preclinical cohorts (2,866,406 cells) comprised 19 primary human T-cell, CAR-T, and CAR-NK CRISPR knockout (KO), interference (CRISPRi), activation (CRISPRa), and knock-in screens (0.95 million cells), 13 tumor immune-sensitization and pharmacotranscriptomic screens (1.18 million cells), 13 pooled CAR signaling-domain libraries (0.55 million cells), and five chronic stimulation or cytokine-modulation studies (0.19 million cells).

Exclusion criteria removed one targeted 477-gene panel study (GSE314616), overlapping meta-atlases or duplicate cohort subsets, murine-only screens, and any dataset overlapping CellGemma's 13 disclosed pretraining corpora, confirming zero accession overlap across all 50 preclinical cohorts. Gene identifiers were mapped byte-for-byte to CellGemma's fixed 20,273-gene HUGO Gene Nomenclature Committee (HGNC) vocabulary with per-cohort binary measured-gene masks ($m_{\mathrm{c}} \in \{0, 1\}^{20,273}$; median coverage 96.4%). Count matrices were library-size normalized to $10^4$ counts per cell and transformed with the natural logarithm $\log(1 + x)$. Quality control removed droplets with low unique molecular identifier (UMI) counts, high mitochondrial-fraction outliers, and doublets, retaining 10,357,342 human cells from 894 unique patients or donors. We annotated nine cell lineages: CAR-T, $CD8^+$ T, $CD4^+$ T, Other T, NK/NKT, Myeloid/CAR-macrophage, Malignant Tumor, Stromal/mesenchymal stromal cell (MSC), and Other. For Figure 1b, we combined the 105 sampled stromal cells with the 2,731 cells labeled “Other” to form a single category of 2,836 cells. Paired control-to-perturbed and longitudinal clinical states were aggregated into 28,676 patient- or donor-compartment pseudobulk and metacell transitions. Ten automated zero-leakage assertions verified strict entity, donor, patient, and hospital disjointness across training (18,911), validation (2,052; five-bucket stratified $n = 1,500$), Axis 1 (4,012 across 31 cohorts), Axis 2 (449 across 10 internal cohorts), and Axis 3 (3,252 across 11 completely unseen clinical centers: GSE253352, GSE246490, GSE235760, GSE197268, GSE304878, GSE223071, GSE261235, GSE294601, GSE324824, GSE290722, and GSE210079).

#### Supplementary Methods S2. Shared-KV LoRA, bounded FiLM architecture, and six-term biological loss

Structured biological context prompts encode perturbation identity and mode, functional-interaction statements from CellGemma's knowledge graph (kg_sentences.json), and CAR construct, target, co-stimulatory domain, and cell-compartment metadata, followed by rank-ordered baseline ("Source:") and domain-mean-prior ("Mean Global prediction:") gene sentences from up to the top 1,000 expressed genes, right-truncated at 2,560 tokens. Rank-16 LoRA adapters were attached exclusively to the 258 KV-sharing-safe query, output, and MLP linear projections of 42-layer CellGemma-E4B (0.446% of backbone parameters) with selective gradient checkpointing across 40 of 42 layers and cache-preserving shared-KV forwarding, verifying numerically matched hidden-state parity (cosine = 0.999999) within 21.75 GiB peak VRAM on a single 48 GiB RTX A6000 GPU.

Concatenated masked last-token and masked attention pooling of final-layer prompt hidden states yielded a 5,120-dimensional vector projected to $h_{\text{ctx}} \in \mathrm{R}^{512}$. In parallel, $x_{\text{ctrl}}$ and $x_{\text{base}} - x_{\text{ctrl}}$ were encoded into $h_{\text{expr}} \in \mathrm{R}^{512}$ (384 and 128 dimensions, respectively), modulated by bounded FiLM (Equation 1 in main text), concatenated as $[h_{\text{ctx}} \mid h_{\text{mod}} \mid h_{\text{ctx}} \odot h_{\text{mod}}] \in \mathrm{R}^{1,536}$, and passed through a two-layer SiLU residual MLP to yield $h_{\text{fused}} \in \mathrm{R}^{512}$ before single-pass 20,273-gene residual decoding (Equation 2). Training proceeded from base CellGemma for 1,000 optimizer steps: 50 head-only warmup steps (learning rate $10^{-3}$) followed by 950 joint steps (LoRA learning rate $6 \times 10^{-5}$, effective batch size 16) using five-bucket polarity-balanced sampling (30% clinical CAR-T, 25% CRISPR LOF, 18% CRISPR GOF/KI, 15% CAR construct, 12% cytokine/drug). Technical artifact transcripts (mitochondrial *MT-* and erythrocyte *HB*-family genes) were excluded from the clinical training loss mask $M_{\text{b}}$ without inference-time masking. In the six-term biological loss (Equation 3), Huber loss used $\delta = 0.25$, $L_{\text{rank}}$ applied a pairwise softplus ranking penalty over 256 gene pairs ($|r_{\text{i}} - r_{\text{j}}| > 0.02$), $L_{\text{sign}}$ applied a softplus sign-margin penalty on $|r_{\text{k}}| > 0.02$ across top-50 DEGs ($T_{50}$), and $L_{\text{hallmark}}$ summed 0.5 cosine distance and 0.5 Huber loss (threshold 0.10) across six curated CAR-T hallmark modules (cytotoxicity, exhaustion, stem/memory, proliferation, CAR targets, and the myeloma BCMA axis). In parallel, discrete autoregressive LoRA-SFT and constrained DPO decoders were trained under full-vocabulary finite-state uniqueness decoding across all 20,273 HGNC symbols.

#### Supplementary Methods S3. 21-arm perturbation comparators, cohort sensitivity, and KG edge ablations

All 21 complete three-axis arms (plus a 49-cohort corpus-scaling ablation evaluated on shared cohorts) were benchmarked on identical held-out stratified panels ($n = 96$ per axis across Axes 1–3; 288 transitions) and the disjoint validation split ($n = 1,500$). Linear, tabular, and retrieval comparators included Coexpr-SVD, Classical Ridge on 512 highly variable genes (HVGs), HistGBDT (PCA-128), $k$-nearest-neighbor (kNN) cosine retrieval, Mean Shift, and No-Change. Neural and foundation comparators included official pretrained Geneformer-V2 and scGPT checkpoints adapted with both linear probes and matched FiLM continuous heads, plus PyTorch implementations of GEARS, CPA, and scGen trained on the unified 20,273-gene corpus. Language-model arms included zero-shot base CellGemma, a CAR-domain calibrated zero-shot decoder, raw and calibrated-shrinkage discrete LoRA-SFT and constrained DPO decoders, and an architecture-matched language-free (No-LLM) FiLM network retaining the exact continuous encoder, FiLM residual head, 102-cohort five-bucket sampling, and six-term loss. For equal-cohort sensitivity diagnostics (Figure S4c), paired differences were averaged within each cohort prior to 10,000 equal-weighted cohort bootstrap resamples. For frozen-weight knowledge-graph edge ablations, all 54 of 96 Axis 1 prompts containing graph edges (15 globally novel, 39 previously observed across other cohorts) were re-evaluated after deleting edge lines or permuting non-target gene names within exact token-length classes across three random seeds while preserving target identity and visible baseline tokens.

#### Supplementary Methods S4. Zero-shot *in silico* CAR-T screen and 12-product external replication

Frozen CAR-CellGemma was evaluated zero-shot on blind external DLBCL infusion metacell baseline GSE197268 (Patient 28; 0% training exposure) across 36 perturbations: 18 literature-validated CAR-T KO enhancers (*SUV39H1*, *DNMT3A*, *PDCD1*, *ID3*, *NR4A1*, *TIGIT*, *ZC3H12A*, *MED12*, *HAVCR2*, *PTPN2*, *TET2*, *PRDM1*, *CD5*, *LAG3*, *CBLB*, *SOX4*, *RASA2*, *TOX*), 6 GOF enhancers (*TCF7*, *BCL6*, *IL15*, *JUN*, *BATF*, *FOXO1*), 8 canonical TCR/effector KO controls (*CD3D*, *CD3E*, *LCK*, *LCP2*, *ZAP70*, *LAT*, *PRF1*, *GZMB*), and 4 synthetic CAR co-stimulatory designs (4-1BBz, CD28z, CD40-41BB-z, CD40-CD28-z). Program scores averaged predicted continuous residuals ($\hat{r}$) relative to $x_{\text{base}}$ across eight curated programs (stem/memory, cytotoxicity, exhaustion, NK-like dysfunction, proliferation, glycolysis, OXPHOS/mitochondrial fitness, and interferon response); because $x_{\text{base}} - x_{\text{ctrl}}$ is constant on a fixed baseline, residual scores yield identical rankings and Mann–Whitney $P$ values to total shifts. Composite metabolic–proliferative fitness summed Proliferation, OXPHOS/Mito, and Glycolysis. Cross-product replication repeated all 36 perturbations zero-shot across 12 external CD19 CAR-T infusion products (three per cohort from GSE235760, GSE241783, GSE297676, and GSE295634; 432 simulations; Figure S5).

#### Supplementary Methods S5. Clinical LOCO modeling, feature-substitution audits, and landmark survival

Across 632 unique baseline patients (662 pre-infusion PBMC, BMMC, or infusion-product samples across 42 clinical cohorts; 16 cohorts contributed unlabeled metacells to the 20,904-metacell manifold while 26 primary cohorts [529 patients; Supplementary Table S2] anchored endpoints), frozen CAR-CellGemma extracted Stream 1 (baseline composition/hallmarks), Stream 2 (simulated infusion-to-early-post counterfactual shifts $\Delta_{\text{virtual}}$ across T/CAR-T and tumor compartments), and Stream 3 (LoRA-adapted metacell embeddings across 20,904 baseline T/CAR-T and paired tumor/microenvironment metacells). Median imputation, standardization, Stream 3 PCA ($k = 16$), hyperparameter selection, and Platt logistic calibration were fit strictly inside LOCO training and inner-validation folds. Regularized

LinearCox heads controlled variance on smaller blind subsets (complete response, GBM survival), while GBDT and 3-Stream Dual-Attention MIL (Equation 4) captured nonlinear interactions on larger pooled and longitudinal cohorts. Comparators included official Geneformer-V2 and scGPT bag-embedding LOCO models, published CAR-T signatures (Fraietta/Deng stem-memory, Deng/Haradhvala exhaustion, Jain/Locke myeloid inflammation, and combined score), and tabular ML baselines (RandomForest, ExtraTrees, MLP). Equal-dimension feature-substitution and incremental-addition audits compared simulated shifts against matched baseline expression summaries under identical LOCO folds. Landmark survival excluded 14 patients progressing or dying before the landmark date (Day 21: blind responder $n = 52$, blind survival $n = 34$; Day 35: blind survival $n = 21$, pooled six-cohort survival $n = 69$). Counterfactual biomarker associations (Figure 5f) were tested across $n = 439$ labeled primary baselines ($n = 119$ with annotated tumor-compartment baselines across 69 infusion-product and 50 blood/marrow samples) with Benjamini–Hochberg correction.

##### Supplementary Methods S6. Individual-patient longitudinal expression auditing and amplitude calibration

Measured follow-up T-cell profiles were re-extracted directly from processed count matrices using identical library-size normalization and natural-log $\log(1 + x)$ transformation, yielding 461,690 external and 363,252 internal follow-up T cells across 232 complete baseline–follow-up pairs (221 patients with non-zero T-cell counts at both time points). External pairs spanned 108 samples from 107 unseen patients: 71 early pairs across 8 cohorts (7 study groups; 14,438 common external genes and 13,173 shared internal–external biological genes) and 37 Day-28 pairs across 4 cohorts (4 study groups; 13,803 common biological genes). Day-28 forecasts conditioned frozen weights exclusively on the Day-28 target window. To avoid shared-baseline subtraction artifacts, patient-specific five-program MAE was evaluated directly on follow-up states via 19,999 within-block permutations matched by cohort, baseline time-point category, and specimen compartment (two-window Holm correction) across exchangeable multi-patient blocks ($n = 68$ early across 9 blocks, excluding 3 singleton blocks; $n = 36$ Day-28 across 3 blocks, excluding 1 singleton block). Exploratory whole-transcriptome amplitude calibration across all $n = 71$ early and $n = 37$ Day-28 pairs fit non-negative global coefficients exclusively on disjoint internal studies ($n = 34$ early; $n = 90$ Day 28; also verified by leave-study-out cross-validation) with neural weights frozen, testing single-parameter scaling ("scaled"), mean-shift plus baseline regression ("simple"), and baseline plus calibrated simulation ("plus") alongside a matched-baseline simulation-swap control and exact study-group sign-flip tests.

#### Supplementary Notes

##### Supplementary Note S1. Per-transition distributions, negative failure cases, and equal-cohort sensitivity

Across all 288 held-out perturbation transitions (Figure S4a,b), 278 (96.5%) achieved positive Top-512 residual Spearman correlation, with medians of 0.330 on Axis 1 unseen perturbations, 0.354 on the 54 globally novel perturbations, 0.602 on Axis 2 unseen internal patients, and 0.563 on Axis 3 blind external hospitals. Only 10 of 288 transitions showed negative residual correlation (7/96 on Axis 1, 2/96 on Axis 2, 1/96 on Axis 3; range −0.104 to −0.316), and Coexpr-SVD scored lower than CAR-CellGemma in 6 of those 10 cases. Equal-cohort-weighted paired bootstraps (10,000 resamples; Figure S4c) confirmed study-level gains of CAR-CellGemma over Coexpr-SVD on unseen perturbations (+0.103; 95% CI 0.059–0.147) and whole-transcriptome blind-hospital shifts (+0.065; 95% CI 0.023–0.112; 9/11 hospitals higher), as well as whole-transcriptome gains over Matched No-LLM FiLM across 9/11 blind hospitals (+0.026; 95% CI 0.010–0.042).

#### Supplementary Note S2. Corpus-size scaling and frozen-weight knowledge-graph context-budget competition

Scaling training from a 49-cohort subset to all 102 cohorts (Figure 2c and Figure S3a,b) lifted disjoint validation Top-512 correlation by 14.2% (0.393 to 0.449 on $n = 1,500$; reaching 0.582 on clinical CAR-T and 0.542 on synthetic CAR constructs), improved six shared blind hospitals (0.494 to 0.544, $n = 48$), eight shared blind responder hospitals (3-Stream MIL AUROC 0.638 to 0.658), blind Day-35 survival (top landmark GBDT Harrell C 0.778 to 0.812; matched Landmark Full GBDT 0.735 to 0.812), and full-corpus pooled clinical response (AUROC 0.603 across 14 cohorts to 0.688 across 22 cohorts), while a six-cohort unseen-perturbation subset showed no statistically significant change (0.251 vs 0.280; $P = 0.32$).

Across the 54 Axis 1 prompts containing knowledge-graph edges, intact interaction text achieved the highest residual correlation on the 15 globally novel targets across 8 cohorts ($\rho = 0.271$ vs 0.269 identity alone, 0.265 scrambled non-target nodes, and 0.255 language-free; cohort-weighted 7/8 cohorts favoring intact over scrambled, 0.291 vs 0.283, $P = 0.20$) and lowered residual RMSE across all 15/15 novel transitions (0.110 vs 0.112 scrambled, paired Wilcoxon $P = 0.041$; vs 0.126 language-free, $P = 6.1 \times 10^{-5}$). Across all 54 edge-bearing prompts combined, however, the 39 previously observed hub genes drove lower intact than scrambled correlation (0.273 vs 0.323; $P = 8.9 \times 10^{-4}$): verbatim edge blocks at high-degree hubs (89–104 edges in *FOXO1* and *PTPN2*) saturated the 2,560-token cap, dropping the domain-prior header in 31/96 Axis 1 prompts and leaving zero visible domain-prior genes in 33/96 prompts.

#### Supplementary Note S3. Extended *in silico* screen rankings and 12-product external replication

In the primary blind DLBCL screen (GSE197268, Patient 28; Figure 4), top composite metabolic–proliferative enhancers were *FOXO1* OE (+0.100; proliferation +0.045, OXPHOS +0.031, glycolysis +0.024, lowest tonic interferon stress −0.125), *RASA2* KO (+0.058), *ZC3H12A* KO (+0.042), *PRDM1* KO (+0.041), *DNMT3A* KO (+0.040; cytotoxicity +0.133), *CD5* KO (+0.038), and *TCF7* OE (+0.036). By contrast, essential TCR/effector KO controls collapsed (*CD3D* −0.237, *LCP2* −0.110, *CD3E* −0.075, *GZMB* −0.041, *PRF1* −0.040, with *ZAP70* KO as one positive outlier). Across all 12 independent external CD19 infusion products (432 zero-shot simulations; Figure S5), the 24 enhancers maintained higher group-median composite metabolic–proliferative fitness than the 8 controls in 11/12 products (4/4 cohorts; median contrast +0.056 vs +0.048 primary) and lower tonic interferon stress in 12/12 products (4/4 cohorts; median contrast −0.0081 vs −0.0073 primary), with consistent cross-product edit ranking (median Spearman $\rho = 0.650$ across 32 single-gene edits, range 0.483–0.893; median $\rho = 0.538$ across the 24 enhancers) while reproducing the single-axis TCR quiescence artifact (8/12 products negative on Stem/Memory minus Exhaustion).

#### Supplementary Note S4. Clinical feature-substitution audits, biomarker statistics, and amplitude calibration

In equal-dimension LOCO feature-substitution audits, replacing measured baseline expression summaries with simulated $\Delta_{\text{virtual}}$ shifts alongside composition and embeddings added +0.104 pooled response AUROC (study-group bootstrap 95% CI +0.0054 to +0.2156). Point AUROC rose across all 16 tested simulated-feature contrasts, including external substitution (+0.013 without embeddings; +0.012 with embeddings) and external incremental addition (+0.025 from 0.634 to 0.659 without embeddings; +0.021 from 0.647 to 0.669 with embeddings). Across all 16 pooled complete-response cohorts ($n = 292$), CAR-CellGemma AUROCs (0.609–0.654) trailed the published exhaustion signature (0.689), reflecting heterogeneous complete-response criteria across hematologic versus brain-tumor trials. Across the 12 Stream 2 counterfactual biomarkers (Figure 5f; all Mann–Whitney $P \leq 7.7 \times 10^{-5}$, BH $q \leq 1.3 \times 10^{-4}$), responders showed stronger predicted induction of annotated BCMA/MM remodeling ($\rho = +0.36$; +0.04 vs −0.04), IFN-γ/JAK–STAT ($\rho = +0.34$; +0.11 vs +0.01), glycolysis ($\rho = +0.34$; −0.08 vs −0.43), *IFNG* ($\rho = +0.31$; +0.04 vs −0.32), OXPHOS/mitochondrial pathways ($\rho = +0.31$; −0.03 vs −0.19), *GZMB* ($\rho = +0.30$; +0.26 vs −0.04), and T-cell proliferation ($\rho = +0.27$; −0.16 vs −0.46; Spearman $P = 6.94 \times 10^{-9}$), paired with attenuated induction of *TOX* ($\rho = -0.32$; +0.24 vs +0.49), IL-1β/myeloid-stroma inflammation ($\rho = -0.28$; +0.08 vs +0.21), tissue homing/chemokine programs ($\rho = -0.30$; +0.05 vs +0.21), stem/memory scores ($\rho = -0.30$; −0.08 vs +0.02), and *TCF7* ($\rho = -0.34$; −0.05 vs +0.32).

In the 107-patient longitudinal expression audit (Figure S7), uncalibrated frozen CAR-CellGemma achieved five-program early MAE 0.287 (vs 0.378 carry-forward and 0.343 domain mean shift) and strong cross-patient change correlations (OXPHOS $\rho = 0.78$, glycolysis 0.76, proliferation 0.76, exhaustion 0.66, cytotoxicity 0.48), with whole-transcriptome change correlation $\rho = 0.352$ across 14,438 common external genes (vs 0.074 mean shift) and 0.366 across 13,173 shared genes. Single-parameter internal bulk scaling (0.466) reduced external early RMSE from 0.2251 to 0.1543 (vs 0.1710 carry-forward; patient-level mean gain 0.0168, 95% CI 0.0104–0.0236; equal-weighted study-group gain 0.0136, 95% CI 0.0047–0.0216; 6/7 groups improved, sign-flip $P = 0.0469$). Combining calibrated simulated shifts with the internal-fit regression-to-mean baseline ("simple") lowered external early RMSE from 0.1435 to 0.1409 (patient 95% CI 0.00059–0.00459; study-group gain 0.00353, 95% CI 0.00093–0.00627; 5/7 groups improved, $P = 0.0625$; 7/7 groups under leave-study-out cross-validation, $P = 0.0156$), and swapping only the simulated term across matched peers significantly increased error (+0.00148, 95% CI 0.00053–0.00245). At Day 28 ($n = 37$, all pre-infusion blood/marrow pairs returning toward homeostasis), carry-forward RMSE fell to 0.1095 (vs 0.1710 during acute early expansion, where 42/71 pairs transition from *ex vivo* infusion products into *in vivo* circulation), while calibrated simulation matched the regression-to-mean baseline (0.1115 vs 0.1114) alongside sharp patient-specific five-program (Holm $P = 0.0002$) and whole-transcriptome ($P = 5 \times 10^{-5}$) matching.

### Supplementary Table S2

**Supplementary Table S2. Primary clinical CAR-T cohorts evaluated for cross-hospital generalization and clinical outcome stratification (26 cohorts; 529 baseline patients).**

| Study | Accession | Disease (target) | QC cells | Baseline pts | Evaluation role and endpoints |
| --- | --- | --- | ---: | ---: | --- |
| Haradhvala et al., 2022 [1] | GSE197268 | DLBCL (CD19) | 490,381 | 32 | Blind (Axes 3 & 4): 32 resp, 32 CR, 32 PFS, 29 D21-LM |
| Cheloni et al., 2025 [46] | GSE290722 | DLBCL (CD19) | 405,775 | 32 | Blind (Axes 3 & 4): 29 resp, 29 CR, 29 PFS, 17 D35-LM |
| Heczey et al., 2023 [6] | GSE223071 | Neuroblastoma (GD2) | 124,514 | 11 | Blind (Axes 3 & 4): 11 resp, 7 D21-LM |
| Steffin et al., 2025 [4] | GSE253352 | HCC / solid (GPC3) | 27,309 | 11 | Blind (Axes 3 & 4): 11 resp, 8 D21-LM |
| Dhodapkar et al., 2022 [11] | GSE210079 | MM (BCMA) | 155,794 | 6 | Blind (Axes 3 & 4): 5 resp, 5 CR, 6 PFS, 4 D35-LM |
| Guerrero-Murillo et al., 2024 [48] | GSE235760 | B-ALL (CD19) | 48,607 | 5 | Blind (Axes 3 & 4): 5 resp, 5 CR, 5 PFS, 5 D21-LM |
| Geyer et al., 2025 [56] | GSE294601 | AML (CD371) | 234,289 | 5 | Blind (Axes 3 & 4): 5 resp, 5 CR, 3 D21-LM |
| Frigault et al., 2025 [55] | GSE246490 | DLBCL (CD19) | 169,520 | 10 | Blind (Axis 3): longitudinal shifts |
| Wang et al., 2025 [57] | GSE261235 | Pediatric CNS (IL-13Rα2) | 208,646 | 5 | Blind (Axis 3): longitudinal shifts |
| Wang et al., 2024 [5] | GSE304878 | SLE (BCMA/CD19) | 98,650 | 5 | Blind (Axis 3): longitudinal shifts |
| Fischbach et al., 2026 [58] | GSE324824 | MS (CD19) | 136,067 | 4 | Blind (Axis 3): longitudinal shifts |
| Gurevich-Shapiro et al., 2025 [50] | GSE267097 | DLBCL (CD19) | 107,801 | 57 | Blind (Axis 4): 57 resp |
| Yu et al., 2025 [59] | GSE297676 | DLBCL (CD19) | 92,733 | 57 | Blind (Axis 4): 57 resp |
| Brown et al., 2024 [7] | GSE255850 | GBM (IL-13Rα2) | 493,884 | 28 | Blind (Axis 4): 26 resp, 26 CR, 26 PFS |
| Li et al., 2023 [45] | GSE241783 | DLBCL / B-NHL (CD19) | 512,410 | 59 | Blind (Axis 4): 23 resp, 23 CR |
| Ledergor et al., 2024 [51] | GSE274187 | MM (BCMA) | 63,870 | 1 | Blind (Axis 4): 1 resp, 1 CR, 1 PFS |
| Bai et al., 2024 [2] | GSE262072 | B-ALL (CD19) | 695,819 | 82 | Internal LOCO (Axis 4): 82 resp, 82 CR, 76 PFS |
| Rade et al., 2025 [3] | Zenodo14732727 | MM (BCMA) | 437,306 | 53 | Internal LOCO (Axis 4): 53 resp, 53 CR, 53 PFS, 38 D35-LM |
| Frede et al., 2025 [47] | GSE230033 | MM (BCMA) | 47,017 | 17 | Internal LOCO (Axis 4): 17 resp, 17 CR |

| Study | Accession | Disease (target) | QC cells | Baseline pts | Evaluation role and endpoints |
| --- | --- | --- | ---: | ---: | --- |
| Friedrich et al., 2023 [60] | GSE217245 | MM (BCMA/GPRC5D, TCE) | 114,292 | 17 | Internal LOCO (Axis 4): 9 resp |
| Yang et al., 2024 [52] | GSE271915 | MM (BCMA) | 159,709 | 7 | Internal LOCO (Axis 4): 7 resp, 7 CR, 7 PFS, 7 D35-LM |
| Jordana-Urriza et al., 2026 [53] | GSE290061 | MM (BCMA) | 73,171 | 3 | Internal LOCO (Axis 4): 3 resp, 3 CR, 1 PFS, 1 D35-LM |
| Freeburg et al., 2026 [61] | GSE296419 | GBM (EGFR/IL-13Rα2) | 583,325 | 18 | Internal LOCO (Axis 4): 2 resp, 2 PFS, 2 D21-LM, 2 D35-LM |
| Lee et al., 2026 [62] | GSE301286 | MM (GPRC5D, TCE) | 17,224 | 2 | Internal LOCO (Axis 4): 2 resp, 2 CR, 2 PFS |
| Braun et al., 2025 [63] | GSE283144 | MM / PTCL (BCMA/GPRC5D) | 15,115 | 1 | Internal LOCO (Axis 4): 1 resp, 1 CR, 1 PFS |
| Rabilloud et al., 2021 [54] | GSE153697 | B-ALL (CD19) | 2,919 | 1 | Internal LOCO (Axis 4): 1 resp, 1 CR, 1 PFS |
| **Total (26 cohorts)** | **—** | **10 indications, 8 targets** | **5,516,147** | **529** | **11 Axis 3; 439 resp, 292 CR, 242 PFS, 54 D21-LM, 69 D35-LM** |

*Note: The first 11 cohorts represent Axis 3 blind external hospitals (0% training exposure). The four baseline-only Axis 4 blind cohorts (GSE267097, GSE297676, GSE241783, and GSE274187) contributed zero longitudinal transitions to perturbation training and served as 0%-exposure blind external cohorts in Axis 4 and multi-product screening. GSE223071 profiled GD2 CAR-NKT therapy, and GSE217245 ($n = 9$) and GSE301286 ($n = 2$) profiled BCMA/GPRC5D TCE therapy. D21-LM counts denote eligible Day-21 responder landmark patients (54 total / 52 blind responder; 36 total / 34 blind survival across GSE197268 [29], GSE235760 [5], and GSE296419 [2]).*

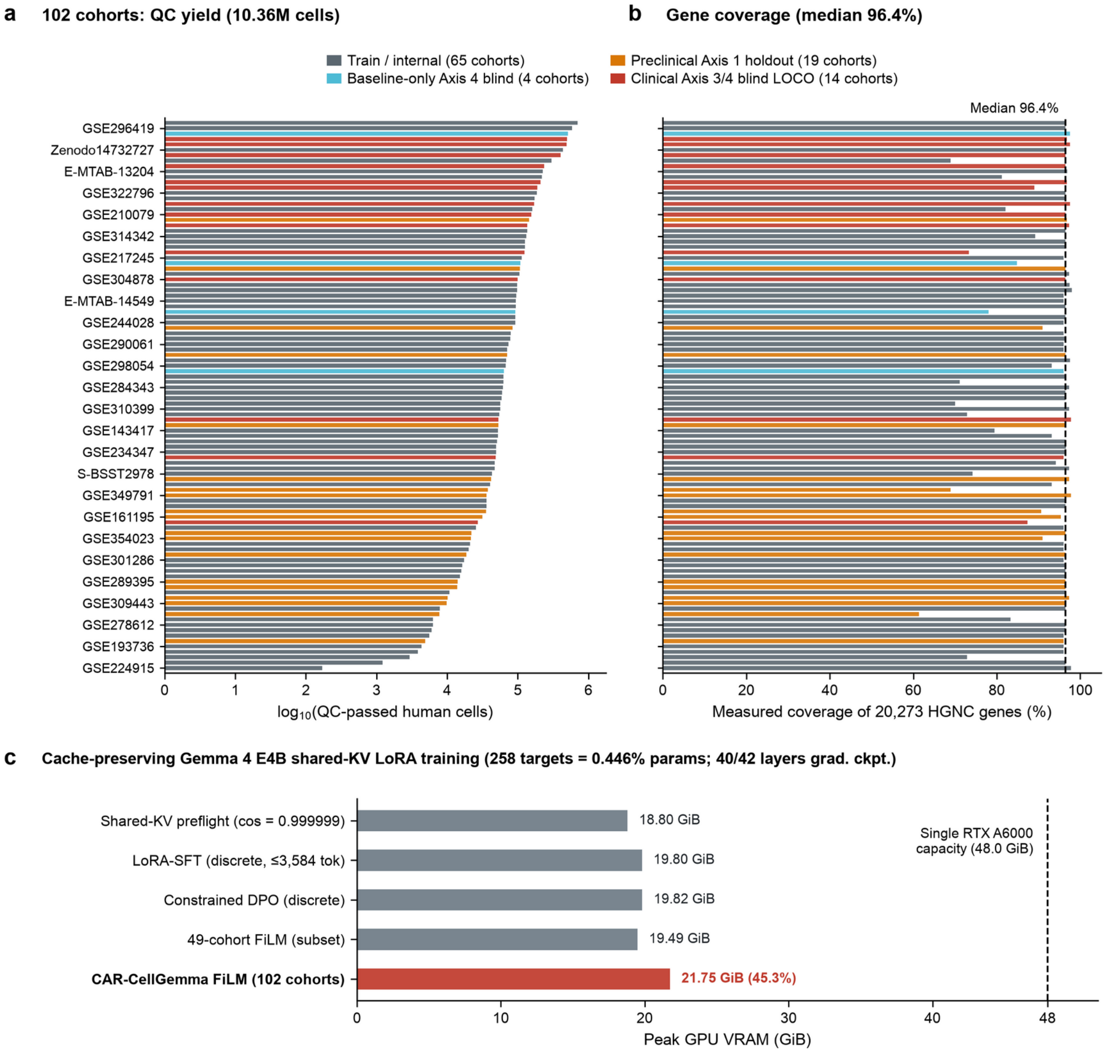


**Figure S1. Cohort-level quality control yield, whole-transcriptome gene coverage, and memory-bounded shared-KV LoRA training across 102 cohorts.**

**(a)** $Log_{10}$ quality-controlled human cell yield across all 102 harmonized cohorts (10,357,342 total cells; every fourth cohort accession labeled on the *y*-axis), colored across four explicit evaluation roles: train/internal (65 cohorts), baseline-only Axis 4 blind (4 cohorts: GSE241783, GSE267097, GSE297676, and GSE274187, which contributed zero transitions to perturbation training and are reconciled in Supplementary Table S1), preclinical Axis 1 holdout (19 cohorts), and clinical Axis 3/4 blind LOCO (14 cohorts).

**(b)** Measured coverage of the unified 20,273-gene HGNC vocabulary across all 102 cohorts in the same vertical order and four-role color scheme (median 96.4%, dashed vertical line).

**(c)** Peak GPU VRAM usage (GiB) with selective gradient checkpointing on 40 of 42 layers (40/42 layers grad. ckpt.) across shared-KV preflight verification (hidden-state cosine = 0.999999), discrete LoRA-SFT (discrete autoregressive cap ≤3,584 tokens), constrained DPO, 49-cohort CAR-CellGemma FiLM (19.49 GiB), and full 102-cohort CAR-CellGemma FiLM (21.75 GiB) relative to 48.0 GiB RTX A6000 capacity.

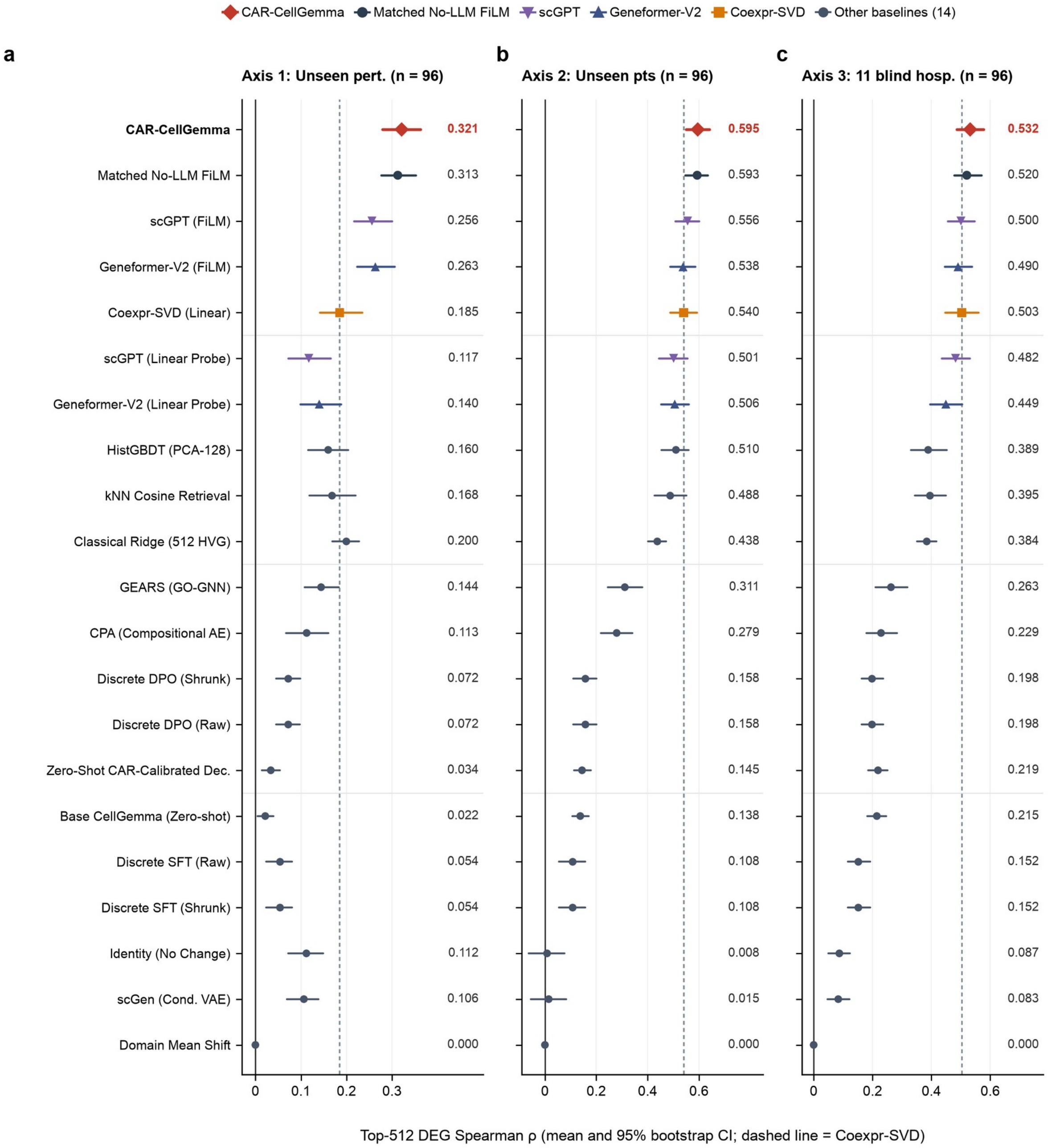



**Figure S2. Complete 21-arm three-axis perturbation benchmark ($n = 96$ per axis; 288 total transitions).**

**(a–c)** Horizontal forest plots of biological-gene Top-512 DEG Spearman $\rho$ (mean and 95% bootstrap CI) for all 21 complete three-axis arms ordered by three-axis macro Spearman $\rho$ across Axis 1 (unseen perturbations, $n = 96$) (a), Axis 2 (unseen internal patients, $n = 96$) (b), and Axis 3 (11 blind external hospitals, $n = 96$) (c). Colors distinguish six legend groups: crimson, CAR-CellGemma; dark slate, architecture-matched No-LLM FiLM; violet, scGPT (FiLM and linear probe); indigo, Geneformer-V2 (FiLM and linear probe); amber, Coexpr-SVD; and gray, all other 14 linear, graph, tabular, retrieval, discrete CellGemma (Zero-Shot CAR-Calibrated Decoder, Discrete LoRA-SFT, and calibrated-shrinkage Discrete DPO [Shrunk]), and constant baselines (Domain Mean Shift sits identically at 0.0 without a bootstrap interval because a constant shift produces zero residual rank variance).

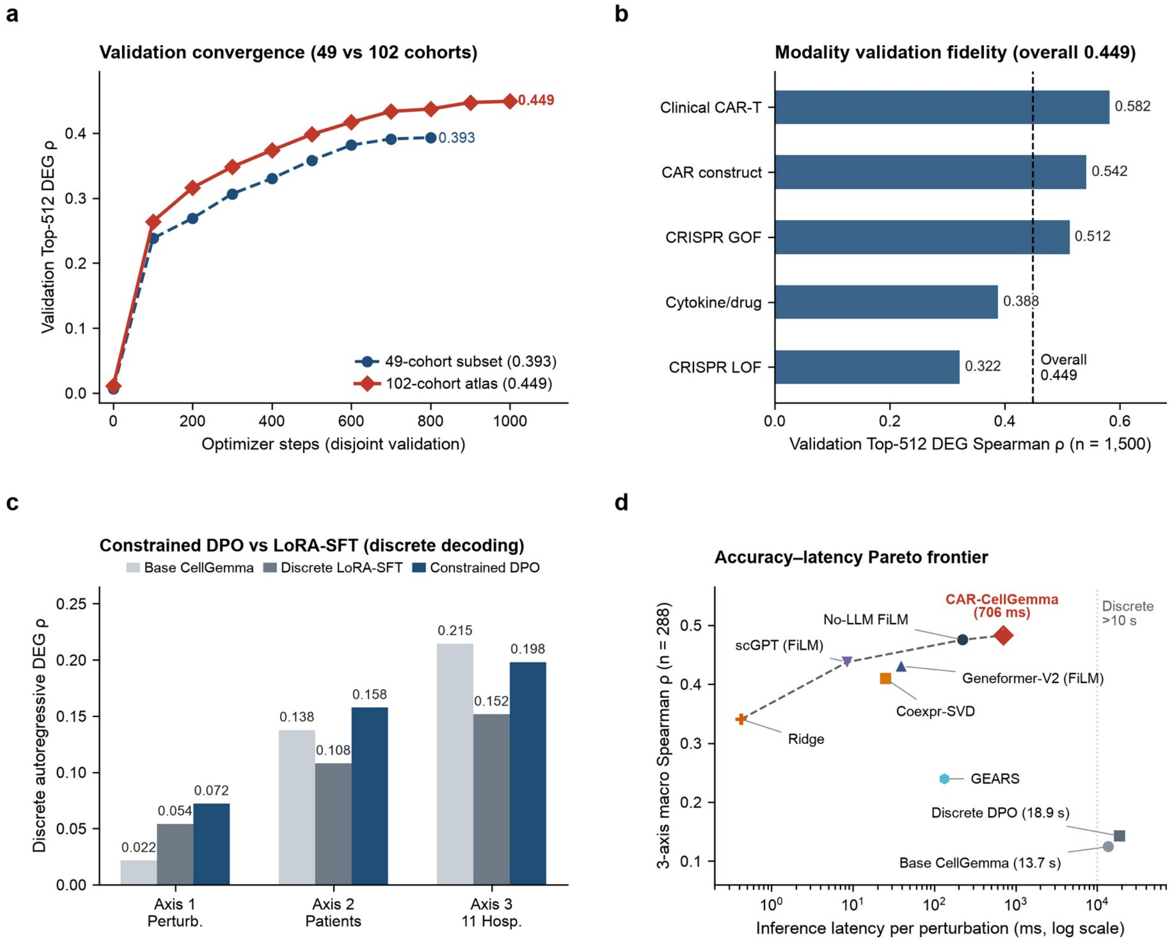


**Figure S3. Validation convergence, modality breakdown, constrained discrete DPO gains, and accuracy–latency Pareto frontier.**

**(a)** Disjoint validation Top-512 DEG Spearman $\rho$ trajectories comparing full 102-cohort CAR-CellGemma across 1,000 optimizer steps (0.449) against a 49-cohort training subset evaluated through its 800-step endpoint (0.393).

**(b)** Modality breakdown on the disjoint validation split at Step 1,000 ($n = 1,500$) across clinical CAR-T (0.582), synthetic CAR constructs (0.542), CRISPR gain-of-function (0.512), cytokine/drug screens (0.388), and CRISPR loss-of-function (0.322).

**(c)** Discrete autoregressive Top-512 DEG Spearman $\rho$ across Axes 1–3 comparing Base CellGemma, Discrete LoRA-SFT, and Constrained DPO, confirming consistent DPO gains over Discrete LoRA-SFT across all three axes (and over Base CellGemma on Axes 1–2; Axis 3 Base CellGemma 0.215 versus DPO 0.198).

**(d)** Accuracy–latency Pareto plot comparing three-axis macro Spearman $\rho$ ($n = 288$) against per-perturbation inference latency (ms, log scale), showing ≈19- to 27-fold speedup of CAR-CellGemma continuous FiLM decoding (706 ms) over discrete autoregressive Base CellGemma (13.7 s) and constrained DPO (18.9 s).

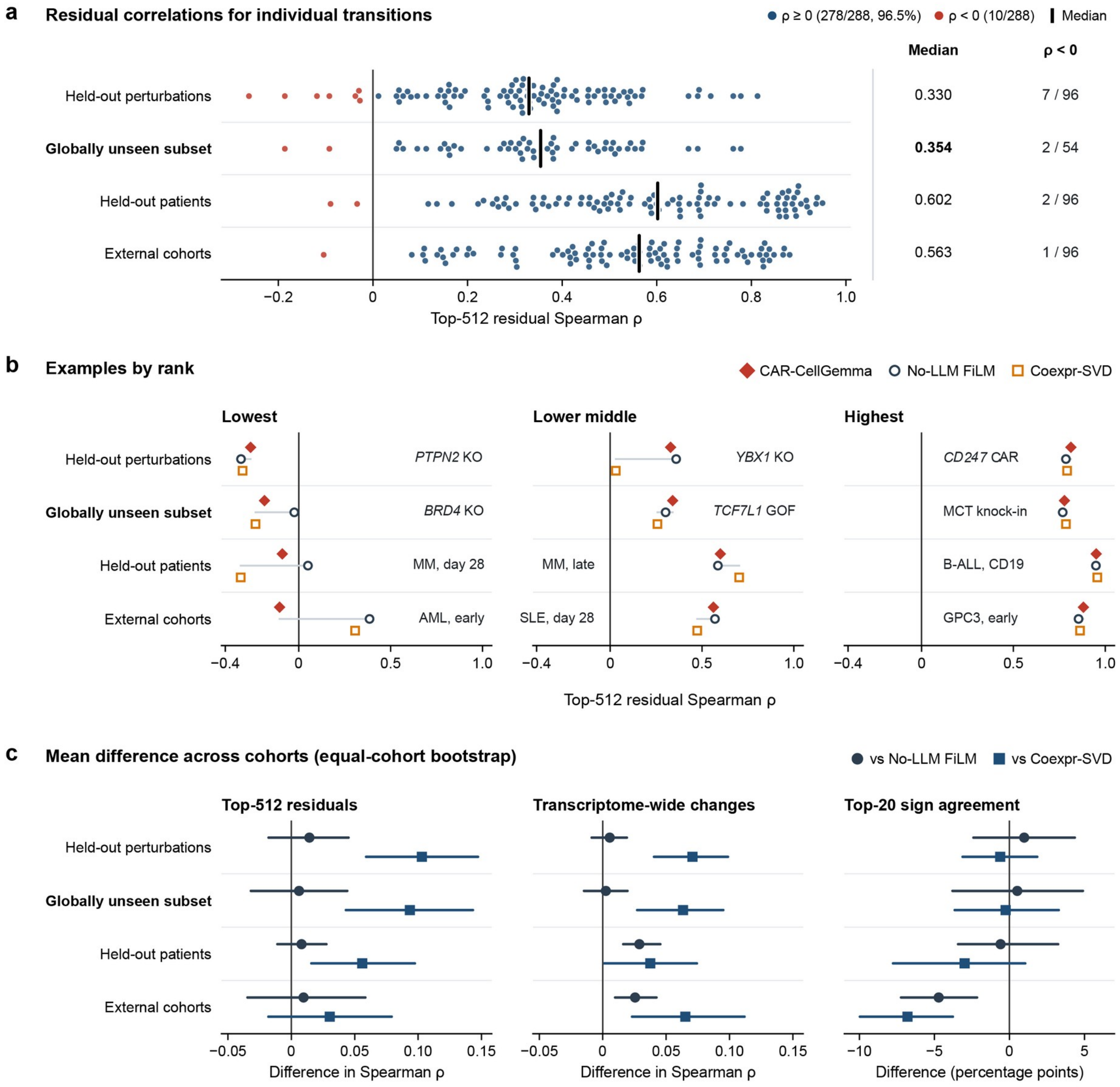


**Figure S4. Complete per-transition score distributions, extreme cases, and equal-cohort sensitivity analysis across all 288 held-out transitions.**

**(a)** Individual Top-512 residual Spearman $\rho$ distributions across held-out perturbations ($n = 96$, median 0.330, 7/96 negative); its nested globally novel perturbation subset ($n = 54$, median 0.354, 2/54 negative); held-out internal patients ($n = 96$, median 0.602, 2/96 negative); and blind external clinical cohorts ($n = 96$, median 0.563, 1/96 negative), confirming positive residual correlation in 278/288 (96.5%) total transitions (10/288 negative).

**(b)** Lowest, lower-middle, and highest ranked transitions in each evaluation set (highlighting *PTPN2* KO, *YBX1* KO, *CD247* CAR, *BRD4* KO, *TCF7L1* GOF, and MCT knock-in cases) comparing CAR-CellGemma (crimson diamonds) against the architecture-matched language-free model (No-LLM FiLM; open charcoal circles) and Coexpr-SVD (open amber squares).

**(c)** Equal-cohort-weighted paired mean differences (points, mean; bars, 10,000-resample cohort bootstrap 95% CI) comparing CAR-CellGemma against the language-free model (No-LLM FiLM; dark slate) and Coexpr-SVD (navy) across Top-512 residual Spearman $\rho$, whole-transcriptome natural-log expression shift ($\Delta \log(1 + x)$) Spearman $\rho$, and Top-20 sign agreement.

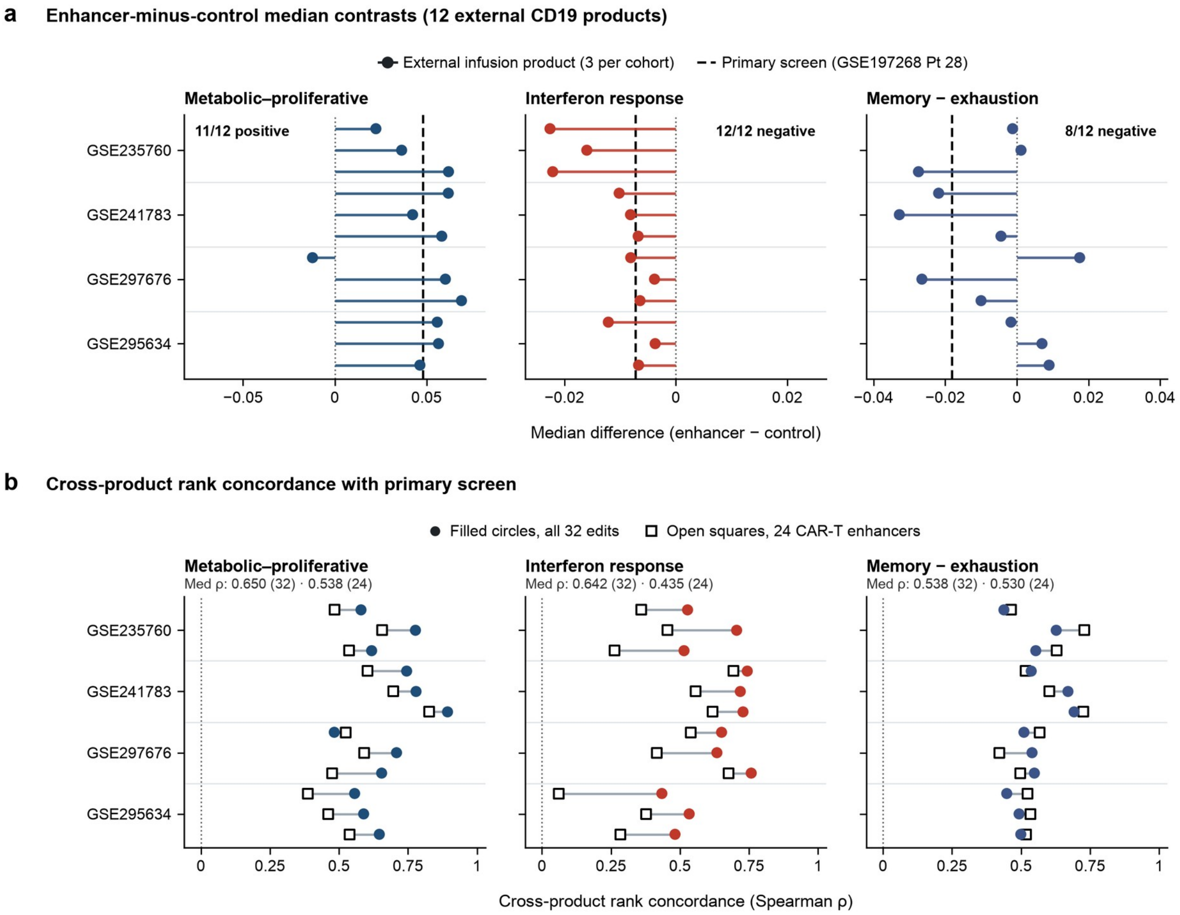


**Figure S5. Zero-shot multi-product replication of the 36-perturbation *in silico* CAR-T engineering screen across 12 external CD19 infusion products (432 simulations).**

**(a)** Enhancer-minus-control median residual contrasts across 12 independent external CD19 CAR-T infusion products from four cohorts (GSE235760, GSE241783, GSE297676, and GSE295634; three products per cohort; dashed vertical line indicates the primary GSE197268 Patient 28 screen) for composite metabolic–proliferative fitness (11/12 products positive), tonic interferon response (12/12 products negative), and single-axis stem/memory minus exhaustion (8/12 products negative, reproducing the primary TCR quiescence artifact).

**(b)** Cross-product rank concordance (Spearman $\rho$) against the primary screen across all 32 single-gene edits (filled circles; median $\rho = 0.650$ for metabolic–proliferative fitness) and restricted to the 24 CAR-T enhancer edits only (open squares; median $\rho = 0.538$).

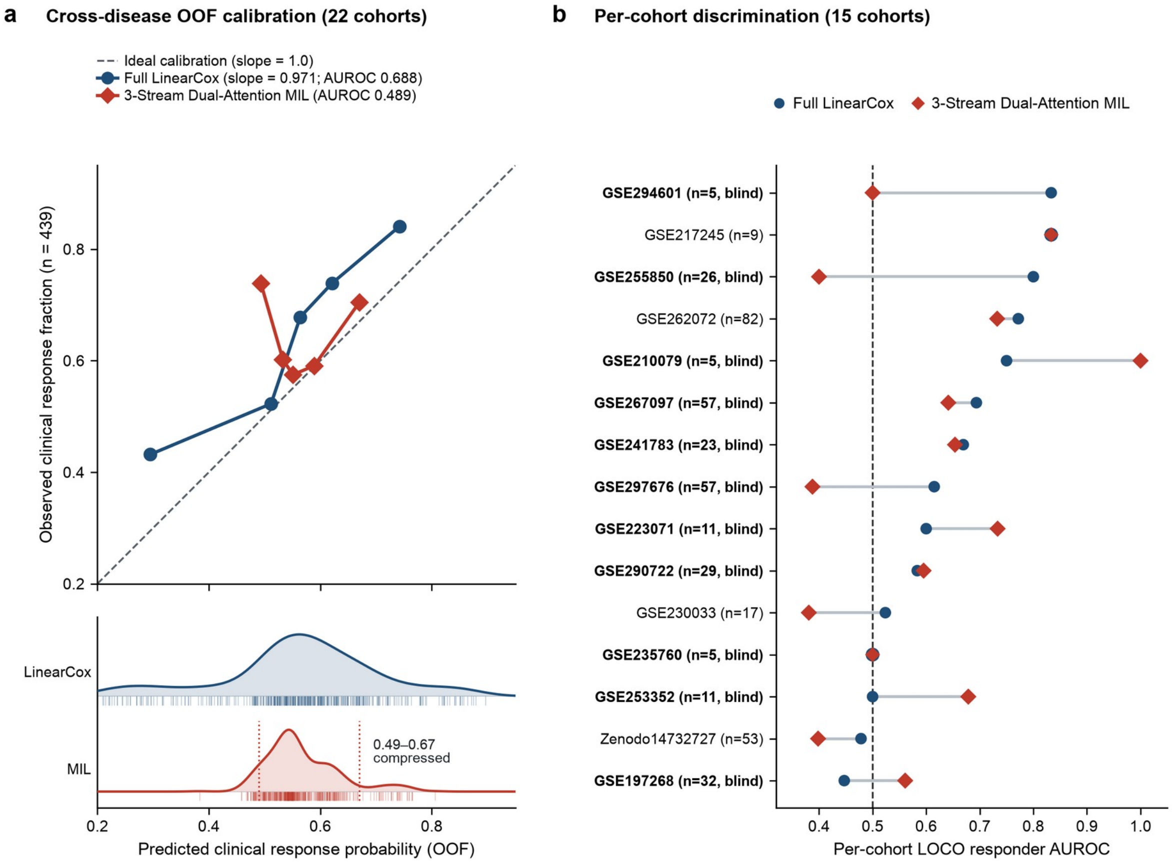


**Figure S6. Cross-disease out-of-fold probability calibration and complete per-cohort LOCO responder discrimination.**

**(a)** Quintile reliability plot comparing out-of-fold (OOF) predicted clinical response probabilities against observed response fractions across $n = 439$ patients (22 cohorts). Full LinearCox maintains monotonic cross-cohort calibration (Platt slope = 0.971; pooled AUROC = 0.688), whereas uncalibrated cross-cohort logit offsets compress 3-Stream Dual-Attention MIL's raw pooled probabilities into 0.49–0.67 (non-monotonic curve; pooled AUROC = 0.489) despite strong within-cohort ranking (panel b) and blind external discrimination (Figure 5a).

**(b)** Per-cohort LOCO responder AUROC across all 15 clinical cohorts with ≥5 patients containing both responder and non-responder outcomes (blind external cohorts annotated explicitly) comparing CAR-CellGemma Full LinearCox (navy) and 3-Stream Dual-Attention MIL (crimson).

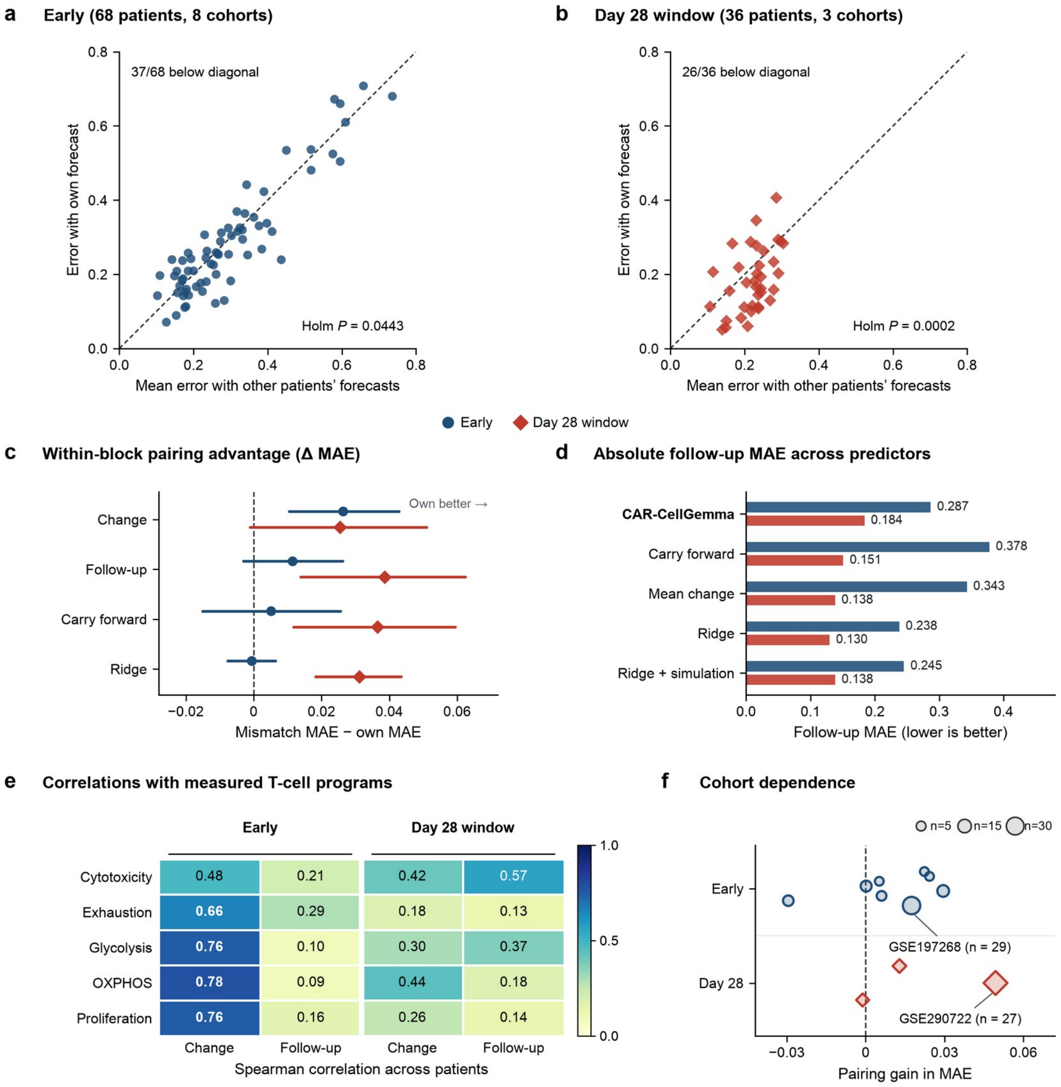



**Figure S7. External patient-level paired longitudinal validation across 107 unseen patients (108 pairs, 461,690 post-infusion T cells).**

**(a–b)** Patient-specific mean absolute error (MAE) across five core T-cell programs comparing each patient's own frozen CAR-CellGemma follow-up MAE ($y$-axis) against mean mismatched-peer MAE within the same cohort, baseline time point, and specimen compartment ($x$-axis). Panels show the exchangeable early follow-up subset ($n = 68$ across eight cohorts, excluding three singleton-block pairs from $n = 71$; Holm-adjusted block-permutation $P = 0.0443$) (a) and Day-28 follow-up subset ($n = 36$ across three cohorts, excluding one singleton-block pair from $n = 37$; Holm $P = 0.0002$) (b).

**(c)** Within-block pairing advantage (mismatch minus own MAE; mean and 5,000-resample patient bootstrap 95% CI) for CAR-CellGemma change and follow-up predictions compared against carry-forward and leave-study-out Ridge regression.

**(d)** Absolute five-program follow-up MAE across all five evaluated predictors in both early ($n = 68$) and Day-28 ($n = 36$) windows: frozen uncalibrated CAR-CellGemma (0.287 early; 0.184 Day 28), carry-forward (0.378; 0.151), domain mean shift (0.343; 0.138), and supervised leave-study-out Ridge regression without (0.238; 0.130) or with simulation features (0.245; 0.138). Frozen CAR-CellGemma outperforms carry-forward and domain mean shift at early follow-up, whereas supervised Ridge trained on follow-up states and Day-28 baseline proximity yield lower uncalibrated MAE, motivating the single-parameter internal amplitude calibration reported in Results.

**(e)** Cross-patient Spearman correlations (color scale 0 to 1) between predicted and measured T-cell program changes and follow-up states across cytotoxicity, exhaustion, glycolysis, oxidative phosphorylation, and proliferation at early and Day-28 windows (early change $\rho = 0.48$–$0.78$).

**(f)** Per-cohort patient-matching MAE gains across early and Day-28 external cohorts (circle area proportional to cohort patient count $n$, with arrows highlighting the largest cohorts GSE197268 [$n = 29$] and GSE290722 [$n = 27$]).

### Supplementary Table S1

**Supplementary Table S1. Complete catalog of all 102 harmonized human single-cell RNA sequencing cohorts (10,357,342 quality-controlled cells; 894 patients or donors) in the CAR-CellGemma pan-CAR atlas.**

| Study | Journal | Accession | Domain | Disease / system (target) | QC cells | Genes (%) | Pts / donors | Split role |
|---|---|---|---|---|---:|---:|---:|---|
| Bai et al., 2024 | Nature | GSE262072 | Clinical CD19 / heme CAR-T | B-ALL (CD19) | 695,819 | 96.4 | 88 | Train / Internal |
| Li et al., 2023 | Cancer Cell | GSE241783 | Clinical CD19 / heme CAR-T | DLBCL / B-NHL (CD19) | 512,410 | 97.5 | 59 | Train / Internal (Axis 4 outcome- & transition-blind) |
| Haradhvala et al., 2022 | Nat. Med. | GSE197268 | Clinical CD19 / heme CAR-T | DLBCL (CD19) | 490,381 | 97.5 | 32 | Blind external (Axis 3 / 4) |
| Cheloni et al., 2025 | Nat. Commun. | GSE290722 | Clinical CD19 / heme CAR-T | DLBCL (CD19) | 405,775 | 96.4 | 32 | Blind external (Axis 3 / 4) |
| Geyer et al., 2025 | Blood | GSE294601 | Clinical CD19 / heme CAR-T | AML (CD371-IL18) | 234,289 | 96.4 | 5 | Blind external (Axis 3 / 4) |
| Marcoux et al., 2026 | Blood | GSE306092 | Clinical CD19 / heme CAR-T | B-NHL (CD20) | 189,513 | 89.0 | 10 | Blind external (Axis 4) |
| Wilhelm et al., 2024 | JCI Insight | GSE263931 | Clinical CD19 / heme CAR-T | SLE (CD19) | 172,446 | 96.4 | 7 | Train / Internal |
| Frigault et al., 2025 | Blood Adv. | GSE246490 | Clinical CD19 / heme CAR-T | DLBCL (CD19 + anakinra) | 169,520 | 97.5 | 15 | Blind external (Axis 3 / 4) |
| Fischbach et al., 2026 | GEO (UKE Hamburg) | GSE324824 | Clinical CD19 / heme CAR-T | Multiple sclerosis (CD19) | 136,067 | 97.3 | 4 | Blind external (Axis 3 / 4) |
| Herzberg et al., 2025 | J. Immunother. Cancer | GSE275947 | Clinical CD19 / heme CAR-T | B-NHL (CD19) | 135,234 | 96.4 | 12 | Train / Internal |
| Strati et al., 2023 | Cell Rep. Med. | GSE216005 | Clinical CD19 / heme CAR-T | DLBCL (CD19) | 125,571 | 96.4 | 22 | Train / Internal |
| Gurevich-Shapiro et al., 2025 | Cancer Res. | GSE267097 | Clinical CD19 / heme CAR-T | DLBCL (CD19) | 107,801 | 84.8 | 68 | Train / Internal (Axis 4 outcome- & transition-blind) |
| Wang et al., 2026 | GEO (PLA Gen. Hosp.) | GSE295634 | Clinical CD19 / heme CAR-T | NHL (CD19) | 97,943 | 98.0 | 11 | Train / Internal |
| Louie et al., 2023 | Nat. Commun. | GSE224550 | Clinical CD19 / heme CAR-T | B-ALL / B-NHL (CD19) | 95,512 | 96.0 | 4 | Train / Internal |
| Ponzo et al., 2025 | J. Immunother. Cancer | E-MTAB-14549 | Clinical CD19 / heme CAR-T | B-ALL (CD19) | 93,693 | 96.0 | 3 | Train / Internal |
| Maurer et al., 2024 | Blood | GSE273170 | Clinical CD19 / heme CAR-T | DLBCL (CD19) | 93,343 | 96.4 | 10 | Train / Internal |
| Yu et al., 2025 | J. Immunother. Cancer | GSE297676 | Clinical CD19 / heme CAR-T | DLBCL (CD19 axi-/tisa-cel) | 92,733 | 78.0 | 57 | Train / Internal (Axis 4 outcome- & transition-blind) |
| Cao et al., 2025 | Nat. Commun. | GSE207192 | Clinical CD19 / heme CAR-T | DLBCL (CD19) | 78,790 | 96.0 | 7 | Train / Internal |
| Kaminski et al., 2024 | Blood | GSE266486 | Clinical CD19 / heme CAR-T | DLBCL (CD19) | 68,778 | 97.5 | 6 | Train / Internal |
| Diorio et al., 2026 | J. Immunother. Cancer | GSE309375 | Clinical CD19 / heme CAR-T | B-ALL (CD19/CD22) | 62,685 | 96.4 | 16 | Train / Internal |
| Sheih et al., 2020 | Nat. Commun. | GSE125881 | Clinical CD19 / heme CAR-T | B-ALL / CLL / NHL (CD19) | 62,167 | 71.1 | 16 | Train / Internal |
| Paruzzo et al., 2026 | Nat. Med. | GSE311890 | Clinical CD19 / heme CAR-T | B-cell lymphoma (CD19) | 49,480 | 96.6 | 1 | Train / Internal |
| Guerrero-Murillo et al., 2024 | Cell Rep. Med. | GSE235760 | Clinical CD19 / heme CAR-T | B-ALL (CD19) | 48,607 | 96.0 | 5 | Blind external (Axis 3 / 4) |
| Good et al., 2022 | Nat. Med. | GSE168940 | Clinical CD19 / heme CAR-T | DLBCL (CD19) | 6,316 | 83.3 | 9 | Train / Internal |
| Rabilloud et al., 2021 | Nat. Commun. | GSE153697 | Clinical CD19 / heme CAR-T | B-ALL (CD19) | 2,919 | 72.9 | 1 | Train / Internal |
| Banerjee et al., 2025 | GEO (MD Anderson) | GSE224915 | Clinical CD19 / heme CAR-T | B-cell malignancy (CD19) | 171 | 97.8 | 2 | Train / Internal |
| Rade et al., 2025 | Cancer Cell | Zenodo14732727 | Clinical BCMA / GPRC5D | MM (BCMA) | 437,306 | 96.4 | 57 | Train / Internal |
| Kethidi et al., 2026 | Nat. Med. | GSE322796 | Clinical BCMA / GPRC5D | MM (BCMA) | 186,257 | 96.4 | 23 | Train / Internal |
| Yang et al., 2024 | Clin. Cancer Res. | GSE271915 | Clinical BCMA / GPRC5D | MM (BCMA) | 159,709 | 82.1 | 7 | Train / Internal |
| Dhodapkar et al., 2022 | Blood Cancer Discov. | GSE210079 | Clinical BCMA / GPRC5D | MM (BCMA) | 155,794 | 96.4 | 11 | Blind external (Axis 3 / 4) |
| Friedrich et al., 2023 | Cancer Cell | GSE217245 | Clinical BCMA / GPRC5D | MM (BCMA/GPRC5D) | 114,292 | 96.0 | 18 | Train / Internal |
| Ho et al., 2026 | Nat. Med. | GSE309403 | Clinical BCMA / GPRC5D | MM (BCMA) | 105,225 | 97.3 | 4 | Train / Internal |
| Wang et al., 2024 | Ann. Rheum. Dis. | GSE304878 | Clinical BCMA / GPRC5D | SLE (BCMA/CD19) | 98,650 | 96.4 | 5 | Blind external (Axis 3 / 4) |
| Cheung et al., 2026 | GEO (Würzburg) | GSE288357 | Clinical BCMA / GPRC5D | MM (BCMA) | 98,329 | 97.4 | 17 | Train / Internal |
| Jordana-Urriza et al., 2026 | Blood Neoplasia | GSE290061 | Clinical BCMA / GPRC5D | MM (BCMA) | 73,171 | 96.0 | 3 | Train / Internal |

| Study | Journal | Accession | Domain | Disease / system (target) | QC cells | Genes (%) | Pts / donors | Split role |
|---|---|---|---|---|---:|---:|---:|---|
| Ledergor et al., 2024 | Blood Adv. | GSE274187 | Clinical BCMA / GPRC5D | MM (BCMA) | 63,870 | 96.0 | 3 | Train / Internal (Axis 4 outcome- & transition-blind) |
| Li et al., 2021 | Mol. Ther. | GSE151310 | Clinical BCMA / GPRC5D | Plasma cell leukemia (BCMA) | 56,646 | 70.0 | 1 | Train / Internal |
| Jallouk et al., 2026 | Cancer Discov. | GSE345979 | Clinical BCMA / GPRC5D | LBCL / MM (allo CD19/BCMA) | 53,432 | 97.8 | 3 | Blind external (Axis 4) |
| Frede et al., 2025 | Leukemia | GSE230033 | Clinical BCMA / GPRC5D | MM (BCMA) | 47,017 | 94.1 | 26 | Train / Internal |
| Herrera et al., 2026 | Nat. Commun. | GSE330627 | Clinical BCMA / GPRC5D | MM (BCMA) | 36,070 | 96.4 | 4 | Train / Internal |
| Samur et al., 2021 | Nat. Commun. | GSE164551 | Clinical BCMA / GPRC5D | MM (BCMA) | 25,387 | 96.0 | 2 | Train / Internal |
| Lee et al., 2026 | Nat. Med. | GSE301286 | Clinical BCMA / GPRC5D | MM (GPRC5D) | 17,224 | 96.0 | 2 | Train / Internal |
| Braun et al., 2025 | Nat. Med. | GSE283144 | Clinical BCMA / GPRC5D | MM / PTCL (BCMA/GPRC5D) | 15,115 | 96.4 | 1 | Train / Internal |
| Atanackovic et al., 2025 | Nat. Commun. | GSE298012 | Clinical BCMA / GPRC5D | MM (BCMA) | 10,731 | 96.4 | 1 | Train / Internal |
| Da Vià et al., 2021 | Nat. Med. | GSE143317 | Clinical BCMA / GPRC5D | MM (BCMA) | 5,577 | 96.0 | 1 | Train / Internal |
| Lee et al., 2023 | Nat. Med. | GSE226335 | Clinical BCMA / GPRC5D | MM (BCMA) | 3,831 | 96.0 | 2 | Train / Internal |
| Freeburg et al., 2026 | Cell | GSE296419 | Clinical solid-tumor CAR-T | GBM (EGFR/IL-13Rα2) | 583,325 | 96.4 | 18 | Train / Internal |
| Brown et al., 2024 | Nat. Med. | GSE255850 | Clinical solid-tumor CAR-T | GBM (IL-13Rα2) | 493,884 | 96.8 | 29 | Blind external (Axis 4) |
| Wang et al., 2025 | GEO (City of Hope) | GSE261235 | Clinical solid-tumor CAR-T | Pediatric CNS tumor (IL-13Rα2) | 208,646 | 96.8 | 6 | Blind external (Axis 3 / 4) |
| Heczey et al., 2023 | Nat. Med. | GSE223071 | Clinical solid-tumor CAR-T | Neuroblastoma (GD2 CAR-NKT) | 124,514 | 73.3 | 12 | Blind external (Axis 3 / 4) |
| Li et al., 2025 | Nat. Med. | GSE284343 | Clinical solid-tumor CAR-T | Neuroblastoma (GD2) | 61,662 | 97.3 | 3 | Train / Internal |
| Steffin et al., 2025 | Nature | GSE253352 | Clinical solid-tumor CAR-T | HCC / solid tumors (GPC3) | 27,309 | 87.3 | 11 | Blind external (Axis 3 / 4) |
| Degagne et al., 2024 | Cancer Immunol. Res. | GSE249316 | Primary T/CAR CRISPR | Allogeneic BCMA CAR-T CRISPR KI/KO | 144,512 | 96.8 | 3 | Blind external (Axis 1) |
| Zhu et al., 2026 | Cell | GSE314342 | Primary T/CAR CRISPR | Primary CD4+ T (CRISPRi) | 131,928 | 89.2 | 4 | Train / Internal |
| McCutcheon et al., 2023 | Nat. Genet. | GSE218985 | Primary T/CAR CRISPR | Primary CD8+ T orthogonal CRISPRa/i | 126,632 | 96.4 | 3 | Train / Internal |
| Schmidt et al., 2022 | Science | GSE190604 | Primary T/CAR CRISPR | Primary T cells (CRISPRa) | 92,273 | 96.4 | 1 | Train / Internal |
| López-Cobo et al., 2024 | Cancer Discov. | GSE244028 | Primary T/CAR CRISPR | CAR-T SUV39H1 KO | 91,504 | 96.0 | 3 | Train / Internal |
| Xie et al., 2025 | GEO (Southern Med. Univ.) | GSE298054 | Primary T/CAR CRISPR | CAR-NK CISH-locus IL-15 knock-in | 67,009 | 93.1 | 3 | Train / Internal |
| Blaeschke et al., 2023 | Cell | GSE232822 | Primary T/CAR CRISPR | Primary T ModPoKI knock-in | 54,934 | 72.9 | 2 | Train / Internal |
| Malhotra et al., 2026 | GEO (AstraZeneca) | GSE339293 | Primary T/CAR CRISPR | BCMA universal CAR-T anti-senescence KI | 53,271 | 96.4 | 4 | Blind external (Axis 1) |
| Roth et al., 2020 | Cell | GSE143417 | Primary T/CAR CRISPR | Primary T pooled knock-in (PoKI) | 52,513 | 79.4 | 3 | Train / Internal |
| Shifrut et al., 2018 | Cell | GSE119450 | Primary T/CAR CRISPR | Primary CD8+ T CROP-seq | 52,181 | 93.2 | 2 | Train / Internal |
| Good et al., 2021 | Cell | GSE189924 | Primary T/CAR CRISPR | CAR-T ID3/SOX4 KO | 20,264 | 96.0 | 2 | Train / Internal |
| Knudsen et al., 2025 | Nature | GSE302504 | Primary T/CAR CRISPR | MM BCMA CAR-T CRISPR KO | 18,680 | 96.4 | 1 | Blind external (Axis 1) |
| Yang et al., 2026 | Nature | GSE309799 | Primary T/CAR CRISPR | CAR-NK OR7A10 GPCR OE | 10,153 | 97.3 | 1 | Blind external (Axis 1) |
| Du et al., 2025 | Sci. Transl. Med. | GSE309443 | Primary T/CAR CRISPR | Anti-Lewis-Y CAR-T PTPN2 KO | 9,768 | 96.4 | 1 | Blind external (Axis 1) |
| Fu et al., 2024 | J. Clin. Invest. | GSE278612 | Primary T/CAR CRISPR | CD19 CAR-T ITK KO | 6,253 | 96.4 | 1 | Train / Internal |
| Nakagawara et al., 2024 | J. Immunother. Cancer | GSE241457 | Primary T/CAR CRISPR | HER2 CAR-T NR4A KO | 6,033 | 96.4 | 1 | Train / Internal |
| Renauer et al., 2026 | GEO (Yale Univ.) | GSE272886 | Primary T/CAR CRISPR | EGFRvIII CAR-T double-KO screen | 4,860 | 96.0 | 1 | Blind external (Axis 1) |
| Legut et al., 2022 | Nature | GSE193736 | Primary T/CAR CRISPR | Primary T genome-scale ORF OE | 4,312 | 96.0 | 1 | Train / Internal |
| Ishikawa et al., 2026 | Mol. Ther. | GSE252998 | Primary T/CAR CRISPR | iPSC-T IL-15/IL-21 knock-in | 1,226 | 96.4 | 2 | Train / Internal |
| Szalata et al., 2024 | NeurIPS / Open Problems | GSE279945 | Tumor sensitization / drug | Human PBMC OP3 144-drug screen | 298,083 | 68.9 | 3 | Train / Internal |
| Dufva et al., 2023 | Immunity | E-MTAB-13204 | Tumor sensitization / drug | Blood cancer CROP-seq (NK/T) | 226,689 | 96.9 | 2 | Train / Internal |
| Frangieh et al., 2021 | Nat. Genet. | SCP1064 | Tumor sensitization / drug | Melanoma Perturb-CITE-seq | 218,331 | 81.2 | 1 | Train / Internal |
| Tay et al., 2024 | GEO (Harvard Univ.) | GSE244180 | Tumor sensitization / drug | Ikaros degradation anti-exhaustion | 84,685 | 91.0 | 4 | Blind external (Axis 1) |

| Study | Journal | Accession | Domain | Disease / system (target) | QC cells | Genes (%) | Pts / donors | Split role |
|---|---|---|---|---|---:|---:|---:|---|
| Du et al., 2024 | GEO (City of Hope) | GSE272474 | Tumor sensitization / drug | MM BCMA CAR-T + TAK-981 | 78,533 | 96.4 | 2 | Train / Internal |
| Aboelella et al., 2026 | Signal Transduct. Target. Ther. | GSE288434 | Tumor sensitization / drug | CD19 CAR-T BCL-2 targeting | 59,507 | 96.4 | 3 | Train / Internal |
| Rendeiro et al., 2020 | Nat. Commun. | GSE111014 | Tumor sensitization / drug | CLL longitudinal ibrutinib PBMC | 40,294 | 93.2 | 4 | Train / Internal |
| Papalexi et al., 2021 | Nat. Genet. | GSE153056 | Tumor sensitization / drug | THP-1 ECCITE-seq checkpoints | 37,424 | 68.9 | 10 | Blind external (Axis 1) |
| Zhao et al., 2026 | GEO (BMS) | GSE301717 | Tumor sensitization / drug | MM T-cell mezigdomide reinvigoration | 36,233 | 96.4 | 4 | Train / Internal |
| Dini et al., 2025 | Nat. Chem. Biol. | GSE274905 | Tumor sensitization / drug | Ovarian multiplex pharmacotranscriptomics | 35,433 | 90.6 | 3 | Blind external (Axis 1) |
| Cohen et al., 2021 | Nat. Med. | GSE161195 | Tumor sensitization / drug | RRMM longitudinal DARA-KRD | 31,631 | 95.3 | 1 | Blind external (Axis 1) |
| Rausch et al., 2026 | GEO (UMC Mainz) | GSE354023 | Tumor sensitization / drug | AML menin inhibition + CLEC12A CAR | 21,805 | 91.0 | 4 | Blind external (Axis 1) |
| Lee et al., 2022 | Cancer Discov. | GSE195814 | Tumor sensitization / drug | CD19 CAR-T + BCL-2 modulation | 13,818 | 96.4 | 1 | Blind external (Axis 1) |
| Chan et al., 2024 | Nature | GSE263256 | Exhaustion / FOXO1 / cyto. | HER2 CAR-T FOXO1 OE | 70,517 | 96.4 | 1 | Blind external (Axis 1) |
| Cano-Gamez et al., 2020 | Nat. Commun. | S-BSST2978 | Exhaustion / FOXO1 / cyto. | Primary CD4+ T cytokines | 43,112 | 74.2 | 4 | Train / Internal |
| Nabar et al., 2026 | GEO (Univ. Penn.) | GSE349791 | Exhaustion / FOXO1 / cyto. | huCART19 intermittent restimulation | 36,261 | 97.7 | 2 | Blind external (Axis 1) |
| Good et al., 2021 | Cell | GSE160174 | Exhaustion / FOXO1 / cyto. | Chronic stim. CAR-T exhaustion | 21,035 | 96.0 | 3 | Train / Internal |
| Doan et al., 2024 | Nature | GSE263156 | Exhaustion / FOXO1 / cyto. | GD2 CAR-T FOXO1 OE | 15,896 | 96.4 | 1 | Train / Internal |
| Deng et al., 2025 | bioRxiv | GSE305987 | CAR construct screens | B7-H3 CAR tonic signaling code (DMG) | 107,273 | 96.4 | 1 | Blind external (Axis 1) |
| Tousley et al., 2023 | Nature | GSE216286 | CAR construct screens | Logic-gated signaling CAR-T | 70,669 | 96.0 | 5 | Train / Internal |
| Castellanos-Rueda et al., 2025 | Sci. Adv. | GSE262686 | CAR construct screens | Combinatorial CAR signaling library | 58,949 | 96.4 | 2 | Train / Internal |
| Lareau et al., 2026 | GEO (MSKCC) | GSE310399 | CAR construct screens | BCMA/CD22 de novo CAR designs | 56,014 | 97.3 | 1 | Train / Internal |
| Tian et al., 2024 | Nat. Commun. | GSE228127 | CAR construct screens | FGFR4/CD276 dual CAR-T (RMS) | 50,369 | 96.4 | 1 | Train / Internal |
| Zhou et al., 2023 | Nat. Immunol. | GSE234347 | CAR construct screens | CD19 CAR CTLA-4 tail fusion | 49,095 | 96.4 | 8 | Train / Internal |
| DeGolier et al., 2026 | Mol. Ther. | GSE313971 | CAR construct screens | CD22 CAR antigen-binding redesign | 46,820 | 97.3 | 2 | Train / Internal |
| Reynolds et al., 2026 | GEO (Univ. Utah) | GSE351007 | CAR construct screens | CD19 CAR CD3ζ ITAM diversity | 41,903 | 97.3 | 1 | Blind external (Axis 1) |
| Gordon et al., 2025 | J. Immunother. Cancer | GSE259352 | CAR construct screens | GBM IL-13Rα2 CAR domain screen | 21,874 | 96.4 | 3 | Blind external (Axis 1) |
| Wang et al., 2025 | GEO (Nanjing Univ.) | GSE289201 | CAR construct screens | PSMA CAR-M combinatorial domains | 16,230 | 96.4 | 3 | Train / Internal |
| Shi et al., 2026 | Cell | GSE289395 | CAR construct screens | Chimeric pTα CAR + YBX1 KO | 14,041 | 96.4 | 1 | Blind external (Axis 1) |
| Gordon et al., 2022 | Nat. Biomed. Eng. | GSE179767 | CAR construct screens | CD19 CAR intracellular domain library | 7,869 | 96.4 | 1 | Train / Internal |
| Labanieh et al., 2022 | Cell | GSE192998 | CAR construct screens | Protease-regulated SNIP CAR-T | 7,707 | 61.4 | 1 | Blind external (Axis 1) |
| **Total / median (102 cohorts)** | **52 clin.; 50 preclin.** | **—** | **7 domains** | **Pan-CAR human whole-transcriptome atlas** | **10,357,342** | **96.4** | **894** | **33 external holdouts (19 Axis 1; 14 clinical Axis 3/4) + 4 baseline-only Axis 4 blind** |

*Note: Across the 102 harmonized cohorts, 65 served as train/internal cohorts, 4 baseline-only clinical cohorts (GSE241783, GSE267097, GSE297676, and GSE274187) carried raw manifest role train with zero perturbation-training transitions and served as 0%-exposure blind external cohorts in Axis 4 clinical evaluation and multi-product screening (alongside baseline-only GSE295634 in Figure S5), 19 served as preclinical Axis 1 perturbation holdouts, and 14 served as clinical Axis 3/4 leave-one-cohort-out (LOCO) holdouts. Abbreviations: Axis 1/3/4, generalization evaluation axes; CAR-NKT, chimeric antigen receptor natural killer T-cell; LOCO, leave-one-cohort-out; QC, quality-controlled; TCE, bispecific T-cell engager; WTA, whole-transcriptome assay.*
